# Nucleoid-associated ParC gradients direct pole-specific assembly of a membrane-destined chemotaxis array

**DOI:** 10.64898/2026.12.02.770788

**Authors:** Jessica K. Panchaud, Hema M. Swasthi, Lyn A. Wang, Gary M. Springstead, Lisa T. Pulianmackal, Julie S. Biteen, Anthony G. Vecchiarelli

## Abstract

ParA-family ATPases use the bacterial nucleoid to position a diverse array of cytoplasmic cargos essential for cell growth and survival. Here, we show how a ParA-like ATPase, ParC, uses the nucleoid to direct assembly of a membrane-associated complex: the chemotaxis array. In *Halothiobacillus neapolitanus*, the daughter cell that lacks an inherited chemotaxis array instead inherits a nucleoid-associated ParC gradient that biases *de novo* array assembly toward its new pole after cell division. Disrupting ParC–DNA binding mislocalizes array assembly but preserves array formation. The adaptor ParP links ParC to the developing array, stimulates ParC ATP hydrolysis most strongly in the presence of DNA, and reduces ParC association with DNA. These findings support a model in which the ParC gradient directs local assembly of the cytoplasmic chemotaxis proteins before membrane chemoreceptors capture and anchor the nascent array. Thus, the bacterial nucleoid can specify where membrane-associated complexes assemble by spatially organizing their cytoplasmic precursors.

**Highlights:**

- An inherited ParC gradient on the nucleoid specifies where a new chemotaxis array anchors on the membrane.
- Loss of ParC–DNA binding reverses pole preference while preserving array assembly.
- ParP links ParC to the developing array and stimulates ParC ATP hydrolysis and nucleoid release.
- The data support a model in which the nucleoid directs assembly of cytoplasmic array proteins prior to membrane capture.

## INTRODUCTION

The assembly of a macromolecular complex must often be coordinated with its placement in the cell. This requirement is especially apparent in chemotactic bacteria, where specialized signaling and motility machineries must be established at specific locations on the cell membrane and maintained across successive divisions. Following cell division, the newly formed cell pole is geometrically similar to the older pole but has a different developmental history, creating a need for molecular cues that distinguish these sites. Understanding how cells generate such cues and couple them to localized complex assembly is central to explaining the emergence and inheritance of cell polarity.

The ParA/MinD family of ATPases provides a widespread means of organizing a bacterial cell, with members controlling chromosome^1^ and plasmid^2^ segregation, division-site selection^3^, and the positioning of diverse protein-based complexes^4–6^ and organelles^7^ (Figure S1A). These ATPases use the nucleoid (ParA-like) or inner membrane (MinD-like) as spatial substrates on which ATP-dependent interactions generate dynamic protein distributions^8–11^. In the DNA segregation systems, ATP-bound ParA associates with the nucleoid via non-specific DNA binding^12–14^, while a cargo-associated partner couples cargo binding to ATPase regulation and local release of ParA from DNA^15,16^. The resulting dynamic ParA gradients on the nucleoid direct cargo movement as well as promote segregation and positioning^17–19^. This strategy has also been proposed to organize protein assemblies such as the carbon-fixing carboxysome organelle^7,20^ and cytoplasmic chemotaxis arrays^21–23^. For example, in *Rhodobacter sphaeroides*, the ParA-like ATPase PpfA uses the nucleoid and the cytoplasmic chemoreceptor TlpT to position and partition cytoplasmic chemotaxis arrays^21–23^. These findings establish the chromosome as a substrate for intracellular organization but raise a broader question: Can nucleoid-based positioning also determine where complexes assemble at the cell membrane?

Membrane-associated chemotaxis arrays provide a system to address this question. These large signaling assemblies couple environmental sensing to changes in flagellar behavior. Methyl-accepting chemotaxis proteins (MCPs) associate with the histidine kinase CheA and the coupling protein CheW to form an interconnected hexagonal lattice that supports cooperative signaling^24^. Array biogenesis therefore requires coordination between membrane-embedded receptors and cytoplasmic signaling components. Although interactions among these proteins enable higher-order assembly, cataloging these interactions does not unequivocally provide the mechanism that directs the location of assembly and coordinates this assembly with the division cycle.

Studies in Vibrio species identified the ParA-like ATPase ParC and its partner ParP as central regulators of polar chemotaxis array organization. In *Vibrio cholerae*, ParC accumulates at the second pole before division and precedes recruitment of chemotaxis proteins, thus preparing both daughters to inherit an array prior to cell division^6^. The transmembrane landmark protein HubP contributes to polar recruitment of ParC^25^, while ParP connects ParC to array components, stabilizes CheA within arrays, and promotes localized assembly^26,27^. These studies establish a molecular connection between polar targeting and array formation. However, the biochemical relationship between ParC’s nucleotide cycle and its spatial activity in the cell remains unclear. In particular, whether ParC uses the nucleoid to generate positional information, and whether this activity can distinguish the site of array assembly, remain unresolved.

Here, we investigate these questions in the gammaproteobacterium *Halothiobacillus neapolitanus*, building on our previous identification of a chemotaxis-associated ParA-family ATPase, ParC, implicated in array organization^28^. We show that *Halothiobacillus neapolitanus* ParC directs a distinct program of array biogenesis: one daughter inherits the pre-existing polar array, whereas the other assembles a new array at its newly formed pole after division. ParC binds nonspecific DNA in an ATP-dependent manner and forms an asymmetric nucleoid-associated gradient that is enriched toward the new pole of the array-deficient daughter before array formation. Disrupting DNA binding by mutating ParC eliminates this spatial bias and favors array assembly at the old pole rather than the new pole, but preserves ParC’s association with arrays and its ability to support their assembly. ParP links ParC to chemotaxis components, stimulates its ATPase activity, and reduces its association with DNA. Together, these findings support a mechanism in which the ParCP system couples nucleoid-derived positional information to localized chemotaxis array assembly and more broadly establishes the nucleoid as a spatial determinant of cellular polarity at the membrane.

## RESULTS

### ParC directs *de novo* chemotaxis array assembly and positioning

Our previous work identified HNEAP_0722 as a ParA-family ATPase encoded within the *H. neapolitanus* chemotaxis operon (Figure 1A) and showed that its deletion disrupts both the assembly and polar localization of chemotaxis clusters^28^. We therefore refer to HNEAP_0722 as ParC. In *Vibrio* species, arrays still assemble without ParC, but mislocalize^5^. To define more precisely how ParC contributes to chemotaxis array biogenesis in *H. neapolitanus*, we revisited this phenotype using three complementary fluorescent reporters that progressively interrogate chemotaxis signaling, array baseplate assembly, and chemoreceptor organization (Figure 1).

**Figure 1.**
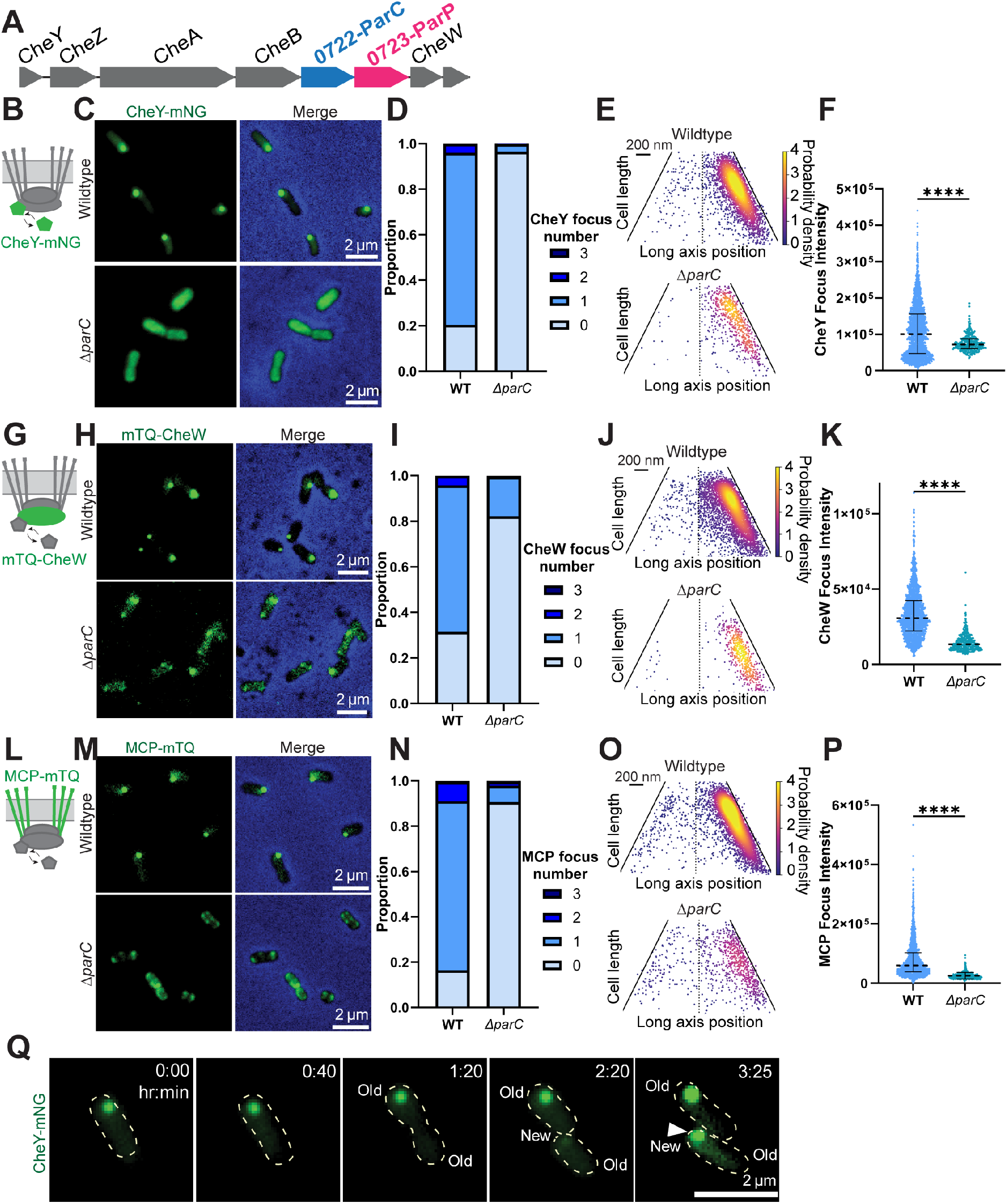
ParC directs *de novo* chemotaxis array assembly at the newly formed cell pole. **a.** Schematic of the *Halothiobacillus neapolitanus* (*Hn*) chemotaxis operon. Putative genes *parC* (Hn0722) and *parP* (Hn0723) are highlighted in dark blue and light blue, respectively. **b.** Simplified diagram of chemotaxis array depicting CheY-mNG in green, illustrating the fluorescent reporter used in subsequent microscopy. **c.** Widefield fluorescence microscopy of CheY-mNG in wildtype (top) and *ΔparC* strains (bottom). Scale bar, 2 µm. **d.** Proportion of cells with 0, 1, 2, or 3 CheY-mNG foci in wildtype and *ΔparC* strains, quantified across three independent biological replicates (≥500 cells per technical replicate, 1000-2500 cells per biological replicate); *p* < 0.0001 by chi-square test. **e.** CheY-mNG focus position along the long cell axis in wildtype (top) and *ΔparC* strains (bottom); each dot represents one focus. Scale bar, 200 nm. **f.** CheY-mNG total focus intensity in wildtype and *ΔparC* strains. Dashed line indicates median, with error bars illustrating the interquartile range; *p* < 0.0001 by Welch’s t-test. **(g-k)** Equivalent analysis for mTQ-CheW **g.** Simplified diagram of chemotaxis array depicting mTQ-CheW (green). **h.** Widefield fluorescence microscopy of mTQ-CheW in wildtype (top) and *ΔparC* (bottom). Scale bar, 2 µm **i.** Proportion of cells by mTQ-CheW foci number; *p* < 0.0001 by chi-square test. **j.** mTQ-CheW focus position along the long cell axis. Scale bar, 200 nm. **k.** mTQ-CheW total focus intensity; *p* < 0.0001 by Welch’s t-test. **(l-p)** Equivalent analysis for MCP-mTQ. **l.** Simplified diagram of chemotaxis array depicting MCP-mTQ (green). **m.** Widefield fluorescence microscopy of MCP-mTQ in wildtype (top) and *ΔparC* (bottom). Scale bar, 2 µm. **n.** Proportion of cells with MCP-mTQ foci number; *p* < 0.0001 by chi-square test. **o.** MCP-mTQ focus position along the long cell axis. Scale bar, 200 nm. **p.** MCP-mTQ total focus intensity; *p* < 0.0001 by Welch’s t-test. **q.** Multigenerational widefield fluorescent time-lapse microscopy of CheY-mNG showing a cell division event and chemotaxis array assembly at the new cell pole, shown by the white arrow. Scale bar, 2 µm. Time annotations reported in hr:min. See Movie 1.

We first monitored the response regulator CheY, which is phosphorylated by the chemotaxis histidine kinase CheA (Figure 1B) and has previously been shown to concentrate at assembled chemosensory clusters^28–30^. A functional CheY-mNeonGreen (CheY-mNG) fusion^28^ formed a prominent focus near one cell pole in the majority of wildtype cells (Figures 1C–1E). Most cells contained a single CheY-mNG focus, with only a small fraction lacking detectable foci or containing multiple foci (Figures 1D and 1E). In contrast, approximately 95% of *ΔparC* cells lacked a detectable CheY-mNG focus (Figures 1C-1E), and the few remaining foci were significantly less intense and highly transient compared to those in wildtype cells (Figure 1F; Movie 1). The data suggest that ParC is required not only for polar positioning of CheY-associated arrays, but also for the robust accumulation of chemotaxis proteins into a discrete cellular assembly.

Because CheY is recruited to the chemotaxis array but is not a structural component of the array itself, we next visualized CheW, the adaptor protein that forms an essential component of the receptor–CheA baseplate^24^ (Figure 1G). In wildtype cells, mTurquoise-CheW (mTQ-CheW) similarly accumulated into a polar focus (Figures 1H–1J). Loss of ParC increased the fraction of cells lacking detectable CheW foci and markedly altered the appearance of those assemblies that remained (Figure 1H). When detectable, the CheW foci in *ΔparC* cells were less sharply defined and significantly dimmer than wildtype arrays (Figure 1K). These observations indicate that chemotaxis components retain some capacity to associate in the absence of ParC, but fail to efficiently mature into the robust polar assemblies characteristic of wildtype cells.

We then asked how ParC influences organization at the level of the membrane-bound receptors by fluorescently labeling methyl-accepting chemotaxis protein HNEAP_0470 with mTurquoise (MCP-mTQ) (Figures 1L). MCP-mTQ formed a single, bright polar focus in approximately 80% of wildtype cells, consistent with incorporation of the receptor into the native polar chemosensory array (Figures 1M-1O). In *ΔparC* cells, this organization was dramatically disrupted. Most cells lacked a prominent MCP focus. Instead, the receptor signal appeared as substantially dimmer puncta distributed along the cell membrane (Figures 1M–1O). When detectable, these MCP assemblies were significantly less intense than wildtype receptor clusters (Figure 1P). Live-cell observations further indicated that these weak receptor assemblies were highly mobile along the membrane rather than stably confined to a pole (Movie 1). Together, the CheY, CheW, and MCP reporters support a model in which small chemotaxis subassemblies, that are not well recognized by CheY, can form independently of ParC. However, ParC is required for efficient coalescence and stabilization into a mature polar chemosensory array that is recognized by CheY.

### ParC directs *de novo* assembly in the array-deficient daughter cell after division

We next used time-lapse microscopy to determine when polar array assembly occurs during the cell cycle. Wildtype cells initially contained a single CheY-mNG focus at one cell pole. Strikingly, this focus remained associated with that pole throughout cell growth and was inherited by one sibling upon division (Figure 1Q). Consequently, this left the other sibling born without an inherited chemotaxis array. Rather than assembling a second array at the opposite pole before cell division, as is the case in *Vibrio* species^31^, this sibling rapidly generated a new CheY-mNG focus after cell division. Also unexpected, this new focus specifically appeared at the newly formed cell pole after division (Figure 1Q). The result is a distinctive inheritance strategy in which one sibling receives the pre-existing old-pole array, whereas the initially array-free daughter assembles a new array *de novo* at its new pole.

These observations reveal a cell-cycle program for chemotaxis array inheritance that differs from the previously described paradigm, in which a second polar array is established before division to ensure that both daughters inherit an array^6,27,31,32^. In *H. neapolitanus*, array inheritance is initially asymmetric, followed by ParC-dependent *de novo* assembly at the new pole of the array-deficient daughter. The rare residual chemotaxis foci observed in *ΔparC* cells retain a mild polar bias but are unstable and inconsistent in which pole they occupy (Movie 1). Thus, our data suggest that ParC makes two, potentially separable, contributions to chemotaxis-array biogenesis: (1) it promotes the efficient formation of a mature higher-order array and, critically, (2) provides the spatial information required to direct that assembly to the newly generated pole. These findings raise the central mechanistic question of how ParC recognizes the new pole in *H. neapolitanus*, which lacks the HubP polar landmark used to recruit ParC in *Vibrio* species^25^.

### ATP-bound ParC binds nonspecific DNA *in vitro* and associates with the nucleoid *in vivo*

Several ParA-family ATPases exploit the bacterial nucleoid as a spatial positioning matrix through ATP-dependent, nonspecific DNA binding^8–10^. This activity was not directly tested in previous studies of ParC^31,32^, so we asked whether *H. neapolitanus* ParC retains this canonical biochemical activity and whether nucleoid association can provide the positional information required for new-pole array assembly. Structural modeling predicts that ATP-bound ParC adopts the characteristic ParA-family ATP-sandwich dimer, with a positively charged surface positioned to accommodate nonspecific DNA binding (Figures 2A, S1B and C). We tested this prediction directly using purified ParC in electrophoretic mobility shift assays. In the presence of ATP, increasing concentrations of ParC progressively retarded the migration of a nonspecific DNA substrate, consistent with concentration-dependent DNA binding (Figure 2B). By contrast, little to no DNA binding was detected with ADP. Thus, ParC associates with nonspecific DNA in a nucleotide-state-dependent manner, with the ATP-bound state strongly favoring DNA interaction.

**Figure 2.**
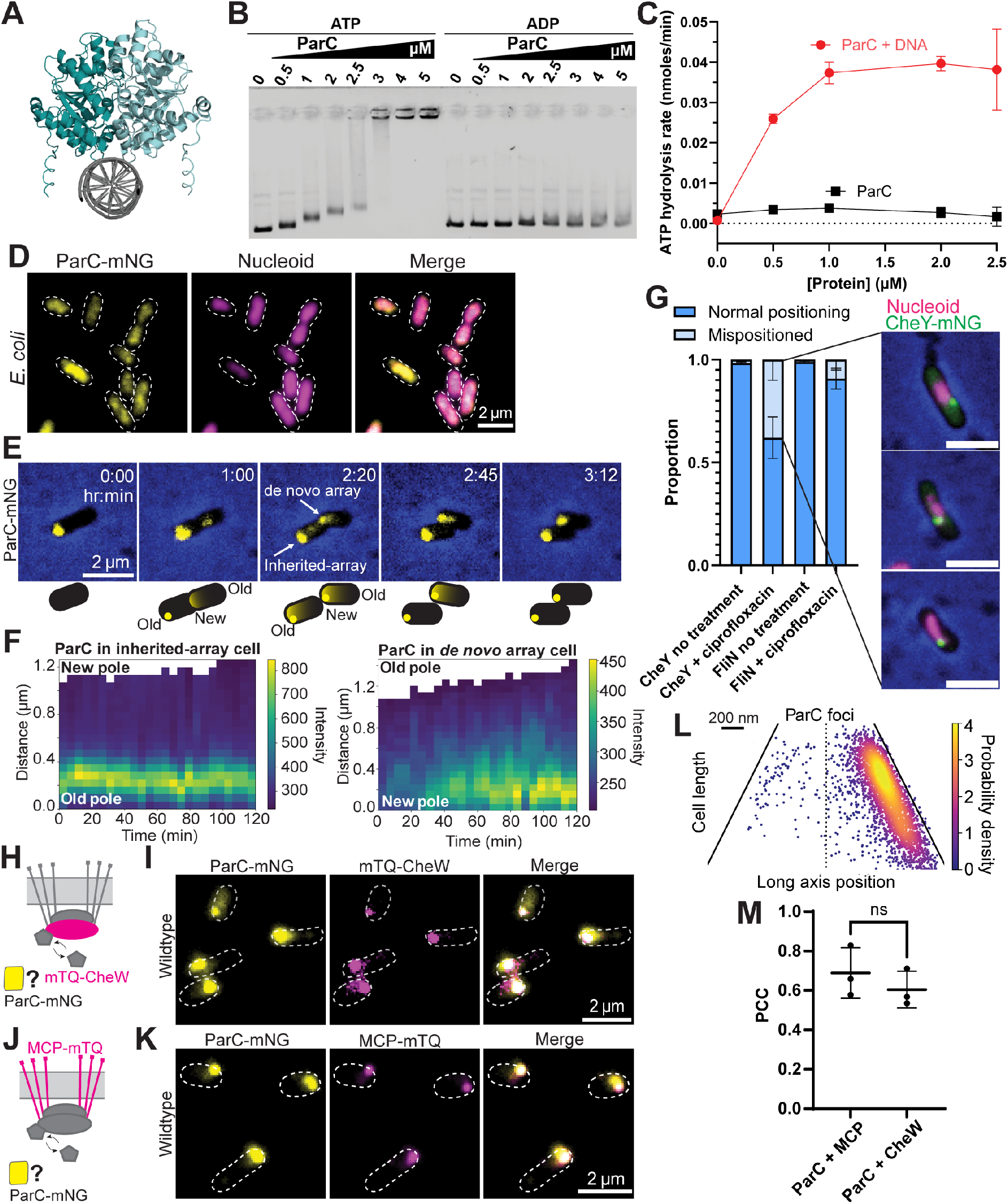
ParC undergoes ATP-dependent nucleoid binding during chemotaxis array assembly. **a.** Alphafold3 (AF3) predicted structure of ATP-bound ParC dimer (blue) docked on a non-specific DNA substrate (grey). Predicted structure has 2 ATP and 2 Mg^2+^ molecules. **b.** Increasing concentrations of purified ParC (µM) are incubated with a DNA substrate (pUC19 – 2.7 kb), in the presence of 1 mM ATP or 1 mM ADP. **c.** ATPase assay comparing ParC activity with and without non-specific DNA stimulation. **d.** *E. coli* cells show ParC-mNG localization over the DAPI-stained nucleoid. Scale bar, 2 µm. **e.** Multigenerational widefield fluorescent time-lapse microscopy of ParC-mNG showing a cell division event and development of the ParC gradient and chemotaxis array assembly. Scale bar, 2 µm. Time annotations specified in hr:min. Below each frame, a simplified diagram depicts ParC dynamics in sibling cells with and without the inherited array following division. **f.** Kymographs of ParC dynamics in the “inherited-array” cell (top) and the “*de novo* array” cell (bottom). **g.** Proportion of cells with normally positioned or mispositioned arrays following ciprofloxacin treatment. Bars represent mean of n = 3 biological replicates; error shows SD. Statistical significance was determined by one-way ANOVA test against CheY no treatment; CheY no treatment vs. CheY ciprofloxacin, p < 0.001; CheY no treatment vs FliN ciprofloxacin, ns; CheY no treatment vs. FliN no treatment, ns. Representative images of mispositioned chemotaxis arrays displayed to the right of the plot. Scale bar, 2 µm. **h.** Simplified diagram of the chemotaxis array depicting mTQ-CheW (pink) and ParC-mNG (yellow), illustrating the fluorescent reporters visualized in the subsequent microscopy. **i.** Widefield fluorescence microscopy of ParC-mNG (yellow) and mTQ-CheW (pink). Merge displays colocalization. Scale bar, 2 µm. **j.** Simplified diagram of the chemotaxis array depicting MCP-mTQ (pink) and ParC-mNG (yellow), illustrating the fluorescent reporters for the subsequent microscopy. **k.** Widefield fluorescence microscopy of ParC-mNG (yellow) and MCP-mTQ (pink). Scale bar, 2 µm. **l.** ParC-mNG focus position along the long cell axis in wildtype shows consistent monopolar array positioning; each dot represents one focus. Scale bar, 200 nm. **m.** Pearson Correlation Coefficient measurements comparing colocalization of ParC-mNG with MCP-mTQ, and ParC-mNG with mTQ-CheW. Each dot represents the average colocalization across a minimum of 5 fields of view for one biological replicate. Three biological replicates for each strain were collected and illustrate colocalization of ParC with both chemotaxis array subunits.

We next determined whether DNA binding was functionally coupled to the ParC nucleotide cycle. Purified ParC alone displayed low but measurable ATPase activity *in vitro*, and addition of nonspecific DNA markedly stimulated ATP hydrolysis by ∼ 10-fold (Figure 2C). Along with the ATP-dependent DNA-binding activity, these results support a biochemical cycle in which ATP-bound ParC associates with DNA and, in turn, DNA promotes progression through the ATPase cycle. These properties are characteristic of nucleoid-binding ParA-family positioning ATPases and suggest that the *H. neapolitanus* nucleoid could serve as a spatial matrix for ParC. To determine whether this intrinsic DNA-binding activity was sufficient to promote nucleoid association *in vivo*, we expressed ParC-mNeonGreen (ParC-mNG) heterologously in *E. coli*. ParC-mNG extensively colocalized with the *E. coli* nucleoid (Figure 2D). Together, the structural, biochemical, and cellular data establish *H. neapolitanus* ParC as an ATP-dependent, nonspecific DNA-binding protein that can associate with the nucleoid *in vivo*.

### Nucleoid-associated ParC is biased toward the new pole prior to array formation

We next examined the dynamics of ParC in its native cellular context. ParC-mNG ultimately accumulated into a prominent polar focus, which has been shown for other ParC ATPases studied^6,31,32^ (Figure 2E). However, our time-lapse microscopy revealed a previously unresolved, diffuse nucleoid-associated population whose distribution changed during the cell cycle (Figure 2E; Movie 2). In cells containing a pre-existing chemotaxis array at the old pole, ParC remained enriched at that position while a lower-intensity ParC population extended across the nucleoid as the cell elongated. Following division, the daughter cell inheriting the pre-existing old-pole assembly retained the strong polar ParC focus (Figures 2E and 2F, S2A). In contrast, the sibling daughter born without an array inherited an asymmetric distribution of nucleoid-associated ParC, with the highest ParC signal adjacent to its newly generated pole and progressively lower signal toward the opposite old pole (Figures 2E and 2F, S2A; Movie 2). Thus, cell division generated two daughter cells with fundamentally different ParC states: one retains ParC associated with an inherited array, whereas the other contains a nucleoid-associated ParC distribution biased toward the new pole. This behavior provides a potential mechanism for breaking symmetry between the two poles of the array-deficient daughter.

To test whether chemotaxis array positioning depends on the location of the nucleoid pole, we treated cells expressing CheY-mNG with the DNA gyrase inhibitor ciprofloxacin. Nucleoid compaction increased the distance between the nucleoid and cell poles, allowing us to distinguish their respective contributions to array positioning. After treatment, approximately 40% of chemotaxis arrays were mispositioned, and strikingly, these arrays were often directly adjacent to a pole of the compacted nucleoid (Figure 2G). Flagella maintained their normal positioning, as assessed by FliN-mNG. Together with the strong bias of nucleoid-associated ParC toward the newly generated pole, these results support a model in which ParC directs the deposition of the developing chemotaxis array at the nucleoid pole. Under normal physiological conditions, the proximity of the nucleoid pole to the cell pole would therefore facilitate the capture of the developing array at the cell pole.

We next asked whether the intense ParC foci correspond to assembled chemotaxis arrays. ParC-mNG was imaged together with either mTQ-CheW, a core component of the chemosensory baseplate (Figures 2H-I, Movie 3), or MCP-mTQ, which reports organization of the chemoreceptor lattice (Figures 2J-K). ParC foci colocalized with CheW and MCP foci at the cell pole (Figures 2I and 2K), and timelapse microscopy showed ParC and CheW undergoing dynamic assembly into a new array in the *de novo* cell following division (Movie 3). Population-level analysis similarly showed that ParC foci were strongly biased toward polar positions (Figure 2L), and quantitative colocalization measurements yielded comparably high Pearson correlation coefficients (PCC) for ParC with either MCP or CheW (Figure 2M). Thus, the polar ParC foci population corresponds with the mature chemotaxis array.

Collectively, these results reveal two spatially distinct states of ParC during the cell cycle. Prior to *de novo* array formation, ATP-bound ParC is asymmetrically distributed on the nucleoid of the array-deficient daughter, with maximal accumulation toward the newly generated pole. Following array assembly, ParC becomes highly enriched at the polar chemotaxis cluster. We therefore propose that ParC cycles between a nucleoid-associated positioning state and an array-associated state. In this model, ATP-dependent nonspecific DNA binding allows the nucleoid to encode spatial information that distinguishes the new pole, while subsequent capture of ParC by the assembling chemotaxis machinery stabilizes the array at this site. This model predicts that specifically disrupting ParC–DNA interactions should uncouple chemotaxis array assembly from accurate new-pole positioning.

### ParC–DNA interactions establish new-pole specificity

Our observations suggest that the asymmetric distribution of nucleoid-associated ParC may provide the positional information required to direct *de novo* chemotaxis array assembly to the new pole. We therefore sought to specifically disrupt ParC–DNA interactions while preserving other functions of the ATPase. Structural modeling of the ATP-bound ParC dimer identified a basic surface near the C-terminus, positioned to contact a nonspecific DNA substrate (Figure 3A, S1B-C). Multiple sequence alignment of this region revealed conservation of several basic residues among ParC homologs from *H. neapolitanus*, *V. cholerae*, and *V. parahaemolyticus* (Figure 3B, S3A-B), as well as other ParA-family ATPases that have been shown to require nucleoid association for their positioning functions^7,9,10,15,17,18,33–35^. In *H. neapolitanus* ParC, three arginine residues cluster within this predicted DNA-binding surface (Figure S3C). We therefore substituted these residues with alanine to generate a putative non-<u>D</u>NA-<u>b</u>inding mutant, hereafter ParC[DB^−^].

**Figure 3.**
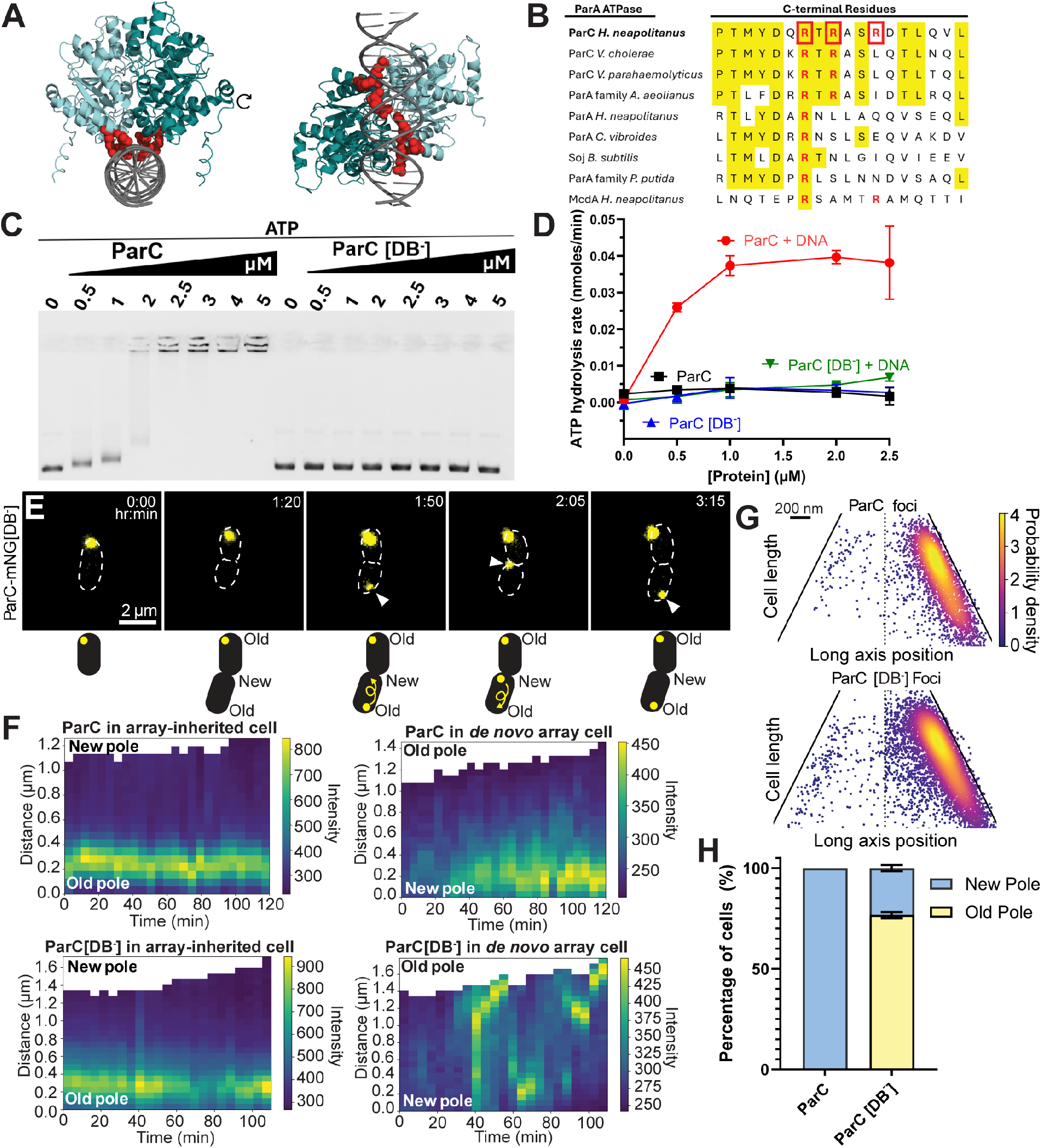
Nucleoid binding by ParC specifies the new pole for chemotaxis array assembly. **a.** AF3 predicted structure as seen in Figure 2a, but with DNA binding residues (R192, R194, R197) highlighted in red on each ParC subunit. **b.** Multiple sequence alignment of *H. neapolitanus* ParC C-terminal residues against other known ParC orthologs and ParA-like proteins. The three arginines highlighted in the AF3 model are boxed in red. Conserved residues are shaded yellow. Conserved arginines are in red text. **c.** Increasing concentrations of ParC or ParC [DB^-^] were incubated with a non-specific DNA substrate (pUC19 – 2.7 kb) and 1 mM ATP. **d.** ATPase assay comparing ParC and ParC[DB^−^] with and without non-specific DNA. **e.** Multigenerational widefield fluorescent time-lapse microscopy of ParC[DB^−^]-mNG. Scale bar, 2 µm. Time annotations measured in hr:min. Simplified diagram depicting ParC dynamics in the inherited-array cell and the *de novo* array cell are displayed below each frame of the timelapse. **f.** ParC-mNG focus position along the long cell axis in wildtype cells reproduced from Figure 2 (top) and in ParC[DB^−^]-mNG (bottom). Scale bar, 200 nm. **g.** Kymographs of wildtype ParC are reproduced from Figure 2. Kymograph of ParC[DB^−^]-mNG illustrates the dynamics of the ParC[DB^−^]-mNG in the inherited-array cell (left) and *de novo* array cell (right). **h.** Percentage of cells with new or old pole positioned arrays after division. After cell division the pole of array assembly was tracked across three biological replicates. Error bars indicate mean and standard deviation; *p* < 0.0001 by chi-square test.

We first tested whether these substitutions specifically disrupted the DNA-binding activity of ParC *in vitro*. Whereas increasing concentrations of wildtype ParC progressively shifted a nonspecific DNA substrate in the presence of ATP, ParC[DB^−^] failed to produce a detectable mobility shift across the same concentration range (Figure 3C). Consistent with loss of productive DNA interaction, the DNA-dependent stimulation of ParC ATPase activity observed for the wildtype protein was also abolished in ParC[DB^−^] (Figure 3D). Importantly, ParC[DB^−^] maintains its intrinsic ATPase activity. When expressed heterologously in *E. coli*, ParC[DB^−^]-mNG lost its association with the nucleoid (Figure S3D). Thus, mutation of the predicted basic DNA-binding surface disrupts ATP-dependent nonspecific DNA association and uncouples the ParC ATPase cycle from stimulation by DNA.

We next asked how loss of nucleoid binding affects ParC dynamics during the cell cycle. ParC[DB^−^]-mNG retained the ability to form discrete cellular foci, indicating that loss of DNA binding did not disrupt ParC recruitment into higher-order assemblies (Figure 3E). However, its cell-cycle dynamics differed markedly from those of wildtype ParC. Wildtype ParC displayed the nucleoid-associated population described above, with the array-deficient daughter inheriting an asymmetric ParC distribution enriched toward the newly generated pole. In contrast, this spatially biased nucleoid-associated population was no longer apparent for ParC[DB^−^] (Figure 3E, 3F and S2B; Movie 4). Instead, following division, ParC[DB^−^] foci exhibited pronounced movement within the array-deficient daughter. Kymographs showed that, whereas wildtype ParC developed a persistent new-pole-biased distribution in the daughter cell, ParC[DB^−^] lacked this directional enrichment and displayed more variable localization over time (Figure 3F and S2B; Movie 4).

Importantly, loss of nucleoid binding did not abolish the overall ability of ParC[DB^−^] foci to occupy a cell pole. Population-level maps showed that both wildtype ParC and ParC[DB^−^] remained strongly enriched near a cell pole (Figure 3G). However, distinguishing the two poles according to cell age revealed a striking inversion in positional specificity. Wildtype ParC foci were detected almost exclusively at the new pole (Figure 3H). In contrast, almost 80% of ParC[DB^−^] foci localized to the old pole. Thus, nucleoid association is specifically required for ParC to distinguish the newly generated pole from the pre-existing pole.

### ParC supports chemotaxis array assembly independently of DNA binding

This separation-of-function phenotype allowed us to determine whether accurate new-pole targeting is itself required for chemotaxis array assembly. mTQ-CheW was imaged together in cells expressing either wildtype ParC-mNG or ParC[DB^−^]-mNG (Figure 4A). Despite its altered pole preference, ParC[DB^−^] foci remained strongly colocalized with CheW. Pearson correlation coefficients between ParC and CheW were indistinguishable between wildtype and ParC[DB^−^] backgrounds (Figure 4B), demonstrating that the DNA-binding-defective ParC variant retains its association with the chemotaxis array. This phenotype is markedly different from the *ΔparC* strain, in which CheW was diffuse or present in substantially weaker assemblies (Figure 4A). Therefore, the nucleoid-binding activity of ParC is dispensable for recruitment to, and formation of, a discrete chemotaxis array.

**Figure 4.**
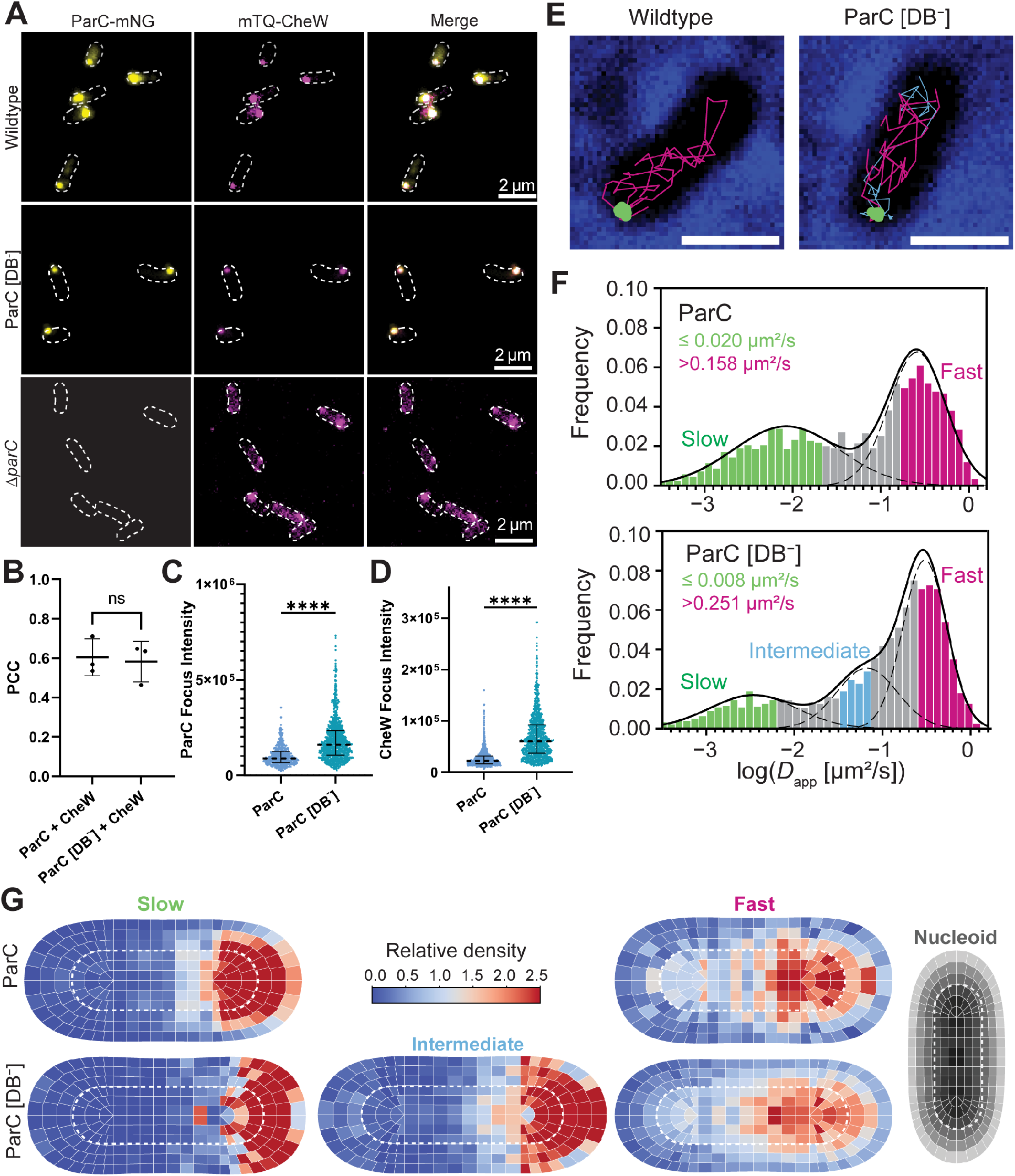
DNA-binding activity of ParC is not required for chemotaxis array assembly. **a.** Widefield fluorescence microscopy of ParC-mNG and mTQ-CheW in wildtype, ParC[DB^−^]-mNG, and *ΔparC* strains. Scale bar, 2 µm. **b.** Pearson Correlation Coefficient (PCC) measurements comparing colocalization of ParC-mNG with mTQ-CheW, and ParC[DB^−^]-mNG with mTQ-CheW. Each dot represents the average colocalization across a minimum of 5 fields of view for one biological replicate. Three biological replicates were collected for each strain. **c.** ParC-mNG and ParC[DB^−^]-mNG total focus intensity. Dashed line indicates median, with error bars illustrating the interquartile range; *p* < 0.0001 by Welch’s t-test. **d.** mTQ-CheW total focus intensity in wildtype and ParC[DB^−^] background strains; *p* < 0.0001 by Welch’s t-test. **e.** Representative ParC-PAmCherry wildtype (left) and ParC[DB^−^]-PAmCherry cell (right) images. Phase-contrast images are overlaid with PAmCherry tracks. Green represents slow tracks, blue represents intermediate tracks, and purple represents fast tracks, based on the diffusion coefficient ranges indicated in ‘f’. Scale bar, 2 µm. **f.** Apparent diffusion coefficient (*D*_app_) distributions for single-molecule ParC-PAmCherry tracks (top, *n* = 2127 tracks, 6 biological replicates) and ParC[DB^−^]-PAmCherry tracks (bottom, *n* = 2926 tracks, 12 biological replicates) fit to a 2-component or 3-component Gaussian mixture model, respectively (dashed and solid black lines). The slow, intermediate, and fast population ranges are represented in green, blue, and purple, respectively. Diffusion coefficient ranges in gray come from highly overlapping populations and were not considered in further analyses. **g.** Normalized localization heatmaps for ParC-PAmCherry (top) and ParC[DB^−^]-PAmCherry (bottom), for slow, fast, and intermediate populations. The colormap indicates the ratio of the localization density in each bin to the average density over the entire heatmap: pixels with values > 1 are enriched for ParC. ParC-PAmCherry has no intermediate population. The heatmaps each report results for *n* > 1000 tracks from *N* > 500 cells. Right: grayscale normalized heatmap for DAPI stain. The area within the white dashed line encompasses 46.9% of the DAPI intensity. This line is superimposed on the ParC heatmaps to indicate the approximate nucleoid position within the normalized cells.

Unexpectedly, ParC[DB^−^] foci were not simply mispositioned but appeared significantly brighter than wildtype ParC, which indicates a larger array cluster (Figure 4C). CheW foci associated with ParC[DB^−^] were likewise significantly brighter than those in wildtype cells (Figure 4D). Thus, abolishing nucleoid association resulted in the formation of enlarged array assemblies at the wrong cell pole. These observations further separate the positioning and assembly functions of ParC and suggest that partitioning ParC between its nucleoid-bound and array-associated states may constrain the amount of ParC available for incorporation into the complex and thus regulate chemotaxis array size.

Together, these data establish the nucleoid as a spatial determinant of chemotaxis array positioning in *H. neapolitanus*. ParC does not require DNA binding to associate with the chemotaxis machinery or to promote formation of a mature array. Rather, ATP-dependent interaction with the nucleoid provides the information required to break pole symmetry and selectively target array assembly to the new pole. In its absence, chemotaxis arrays can still assemble efficiently, and indeed become larger, but preferentially form at the old pole. We therefore propose that the transient asymmetric ParC distribution generated on the nucleoid acts upstream of array capture to specify where *de novo* assembly occurs.

### ParC cycles between a fast nucleoid-associated state and a slow array-associated state

Having found that ParC interacts with both the nucleoid and the chemotaxis array, we asked how these associations shape ParC mobility and localization *in vivo*. We tracked individual molecules of photoactivated ParC-PAmCherry and the DNA-binding-deficient variant ParC[DB^−^]-PAmCherry (Figure 4E). Gaussian fits to the apparent diffusion coefficient (*D*_app_) distributions resolved slow and fast populations for wildtype ParC and an additional intermediate population for ParC[DB^−^] (Figure 4F). To compare the spatial distributions of these populations, we mapped tracks from diffusion coefficient ranges with minimal overlap onto normalized cell geometries (Figure 4G). Slow tracks were strongly enriched at the cell pole in both strains, consistent with ParC association with membrane-anchored chemotaxis arrays. Fast wildtype ParC tracks were enriched over the pole-proximal nucleoid, whereas fast ParC[DB^−^] tracks were more broadly distributed across the cell. This redistribution is consistent with ParC associations with the nucleoid spatially confining the fast population in wildtype cells. The intermediate ParC[DB^−^] population was enriched near the cell pole and largely occupied regions outside the nucleoid volume of the cell, consistent with a cytoplasmic association with array components before stable membrane anchoring. Together, these data support a model in which ParC samples the nucleoid in a fast but spatially restricted state and slows upon capture by the polar array. The persistence of the slow polar population in ParC[DB^−^] indicates that array capture can occur independently of the nucleoid interaction that provides positional information for *de novo* array assembly.

### ParP is the dedicated partner protein that links ParC to the chemotaxis array

We next set out to determine how ParC associates with chemotaxis arrays. In canonical ParA-based positioning systems, cargo recognition is typically mediated by a dedicated partner protein encoded immediately downstream of the cognate ATPase and in the same operon^8,10^. We therefore examined the gene product encoded immediately downstream of *parC* within the *H. neapolitanus* chemotaxis operon (see Figure 1A), which we found to be homologous to the ParP proteins implicated in chemosensory array organization in other bacteria^26,31,32^ (Figure 5A, S4A-D). *H. neapolitanus* ParP is largely predicted to be intrinsically disordered but also contains a C-terminal CheW-like domain and a short N-terminal α-helical domain (NTD) (Figure 5A). This NTD was predicted with high confidence to contact the ParC dimer directly (Figure 5B, S4E-F). This architecture suggests a model in which ParP acts as the cargo adaptor for ParC, physically linking the positioning ATPase to the chemotaxis array while simultaneously regulating its DNA-bound state.

**Figure 5.**
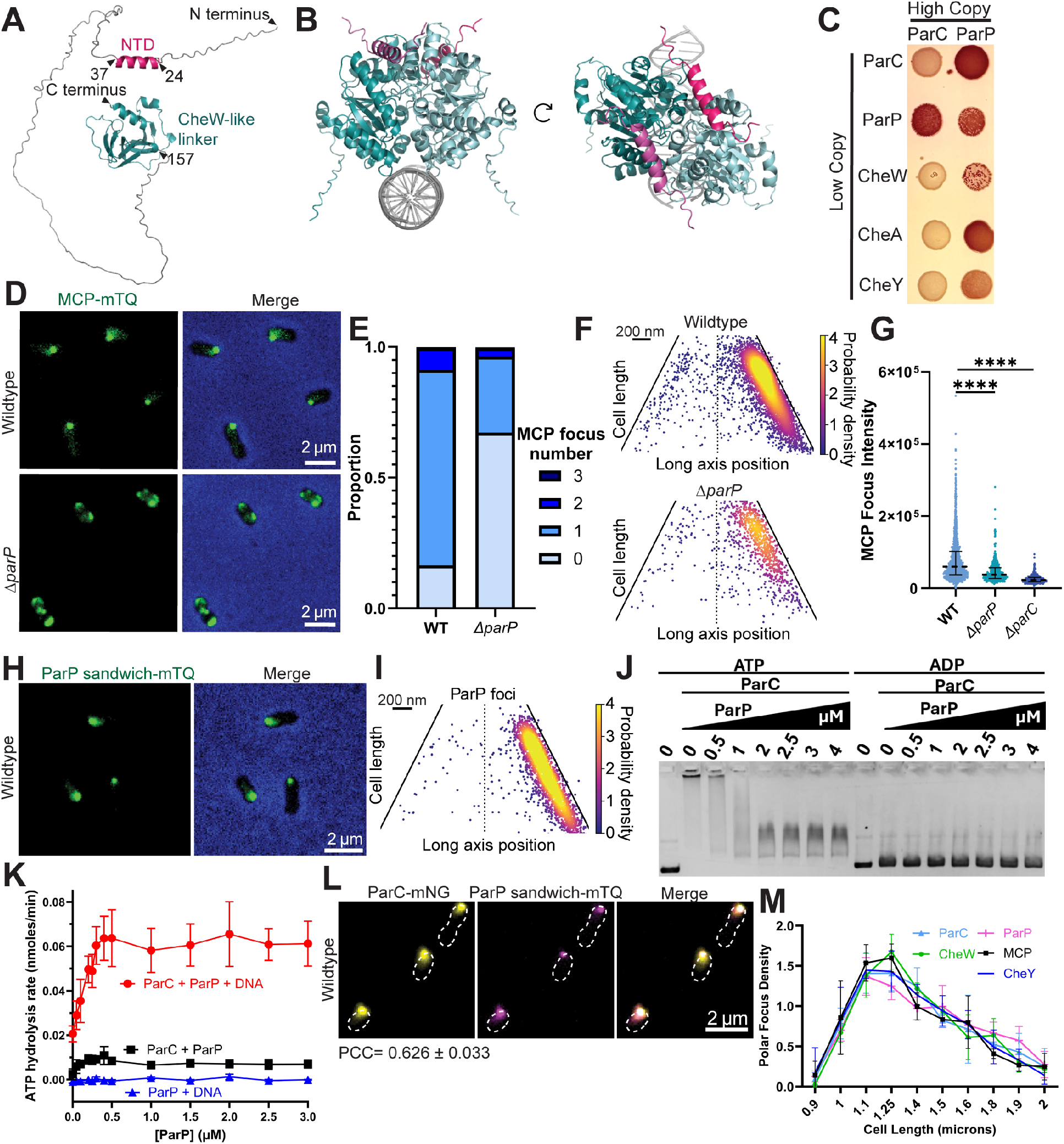
ParP couples chemotaxis array recognition to ParC release from the nucleoid. **a.** AF3 predicted structure of the putative ParP partner protein. A predicted N-terminal α-helix (pink) and CheW-like linker domain (blue) are annotated. **b.** AF3 predicted docking of the N-terminal α-helix of ParP onto the ATP-bound ParC dimer. Two N-terminal α-helices can dock onto a single dimer. **c.** Bacterial two-hybrid (B2H) interaction assay of ParC or ParP against the cytoplasmic subunits of the chemotaxis array. **d.** Widefield fluorescence microscopy of MCP-mTQ in wildtype and *ΔparP* strains. Scale bar, 2 µm. **e.** Proportion of cells with 0, 1, 2, or 3 MCP-mTQ foci in wildtype and *ΔparP* strain, quantified across three independent biological replicates (≥700 cells per replicate); *p* < 0.0001 by chi-square test. **f.** MCP-mTQ focus position along the long axis of wildtype cells reproduced from Figure 1 (top), and *ΔparP* (bottom); each dot represents one focus. Scale bar, 200 nm. **g.** MCP-mTQ focus intensity in wildtype*, ΔparP,* and *ΔparC* strains. Dashed line indicates median, with error bars illustrating the interquartile range; *p* < 0.0001 by Welch’s t-test. **h.** Widefield fluorescence microscopy of ParP sandwich-mTQ illustrating polar localization. Scale bar, 2 µm. **i.** ParP sandwich-mTQ focus position along the long axis of wildtype cells. Scale bar, 200 nm. **j.** EMSA incubating 2.5 µM ParC with an increasing concentration of purified ParP and a non-specific DNA substrate (pUC19 – 2.7 kb), in the presence of 1 mM ATP or 1 mM ADP. **k.** ATPase activity of ParC in the presence of non-specific DNA with increasing concentrations of ParP. **l.** Widefield fluorescence microscopy of ParC-mNG and ParP sandwich-mTQ. PCC was calculated across three biological replicates with a minimum of five fields of view (PCC= 0.626 ± 0.033). Scale bar, 2 µm. **m.** Polar focus density of the indicated fluorescent-labeled array proteins as a function of cell length (µm). Mean ± SD shown across three biological replicates.

We first mapped this interaction network experimentally using a bacterial two-hybrid assay. As expected for a ParA-family ATPase that forms an ATP-sandwich dimer, ParC interacted with itself (Figure 5C). ParP also displayed a strong self-association activity. Most strikingly, ParC and ParP produced a strong interaction signal, supporting a direct association between the two proteins. We next tested interactions of ParC or ParP with the chemotaxis proteins CheW, CheA, and CheY. ParC showed no detectable interaction with any of these array-associated proteins. By contrast, ParP interacted strongly with CheA, also interacted with CheY, and displayed a weaker but reproducible interaction with CheW (Figure 5C). Thus, ParC does not recognize the chemotaxis array directly; rather ParP is the adaptor between ParC and its chemotaxis array cargo.

### ParP localizes to the new cell pole and promotes chemotaxis array assembly

If ParP serves as the cargo adaptor for ParC, its loss should compromise array assembly in a manner analogous to loss of ParC. We therefore examined MCP-mTQ organization in cells lacking ParP. While wildtype cells predominantly contained a single bright polar MCP focus, approximately 70% of *ΔparP* cells failed to assemble a prominent MCP cluster, similar to the *ΔparC* phenotype (Figures 5D-F). Likewise, the MCP signal in *ΔparP* cells frequently appeared as weak, dispersed unstable assemblies rather than a single robust polar cluster (Figures 5G; Movie 5). These results indicate that ParP is required for efficient coalescence of MCPs into a mature chemotaxis array.

To determine where ParP itself localizes, we generated a functional internally tagged ParP sandwich fusion in which mTurquoise was inserted within a predicted intrinsically disordered region between alanine 50 and threonine 51(Figure S4G-I). ParP sandwich-mTQ formed prominent foci near the cell pole in wildtype cells (Figure 5H-I), closely resembling the positioning patterns of ParC foci and chemotaxis array components described above. Together with the interaction data, this localization supports the idea that ParP is physically incorporated into, or tightly associated with, the polar chemosensory complex.

### ParP stimulates ParC ATP hydrolysis and promotes its release from DNA

We next asked whether interaction with ParP alters the DNA-bound state of ParC. A fixed concentration of ParC was incubated with nonspecific DNA and ATP under conditions that produced a robust electrophoretic mobility shift, after which increasing concentrations of ParP were added (Figure 5J). Strikingly, addition of ParP progressively restored migration of the DNA substrate, indicating that ParP either destabilizes or prevents ParC binding to DNA. With ADP, ParC failed to produce a comparable DNA shift, and addition of ParP did not generate a new shifted species, indicating that ParP itself does not appreciably bind nonspecific DNA. Thus, ParP acts directly on the ATP-bound ParC–DNA state and promotes its release.

We then tested whether DNA release was coupled to stimulation of the ParC ATPase cycle. ParP strongly stimulated ATP hydrolysis by ParC when nonspecific DNA was present, providing up to an additional 3-fold stimulation compared to DNA stimulation alone (Figure 5K). ParP produced substantially weaker stimulation in the absence of DNA, indicating that its regulatory activity is greatest when ParC is in its DNA-bound state. The data suggest that ParP recognizes nucleoid-bound ParC and stimulates ATP hydrolysis, thereby driving conversion from a DNA-binding-competent ATP state toward a DNA-released state.

Finally, we set out to determine ParP localization and dynamics relative to the nucleoid- and array-associated populations of ParC. In cells coexpressing ParC-mNG and ParP sandwich-mTQ from their endogenous loci, ParP and ParC colocalized at the new cell pole of the array-deficient daughter following division (Figure 5L; Movie 6). When comparing focal densities of ParC and ParP with all array components, the density of polar foci showed a similar cell-length dependence, suggesting a concurrent assembly model, although the order of recruitment may fall below the spatiotemporal resolution of our imaging (Figure 5M). Together, these findings support a model in which ParP couples the ATPase cycle of nucleoid-bound ParC to the spatial organization of a membrane-associated complex.

## DISCUSSION

Our findings establish the nucleoid as a critical spatial determinant of new-pole chemotaxis array assembly in *H. neapolitanus* and identify ParP as both the cargo adaptor and ATPase regulator of nucleoid-bound ParC (Figure 6). ParC binds nonspecific DNA in an ATP-dependent manner and forms a nucleoid-associated gradient enriched toward the newly generated pole of the sibling cell that lacks an inherited array (Figure 6A). We propose that during cell growth, a small fraction of ParC is continuously released from the existing polar array and binds the adjacent nucleoid, establishing a concentration gradient that decreases with distance from the array as ParC diffuses along the nucleoid (Figure 6B). Following cell division, the nucleoid associated ParC gradient in the daughter cell lacking an array provides a spatial framework for new-pole array assembly (Figure 6C). ParP connects ParC to chemotaxis array components while stimulating ParC ATPase activity and altering its DNA-bound state, thereby coupling nucleoid-based positional information to the developing chemosensory complex. We therefore propose a stepwise, ParC-dependent assembly mechanism in which ParC–ParP interactions promote the local coalescence of CheW and CheA on the nucleoid proximal to the new pole following cell division (Figure 6C). As this cytoplasmic subassembly forms, MCPs diffuse laterally within the inner membrane and engage the nascent CheW–CheA complex, capturing and anchoring it at the membrane to establish a mature polar chemotaxis array. ParP stimulation of ParC ATPase activity and nucleoid release provides a mechanism for nucleoid detachment of the mature membrane-embedded polar array. We propose that nucleoid binding by ParC functions as an intracellular coordinate system that directs the assembly of a membrane-associated sensory organelle to a defined cellular pole.

**Figure 6.**
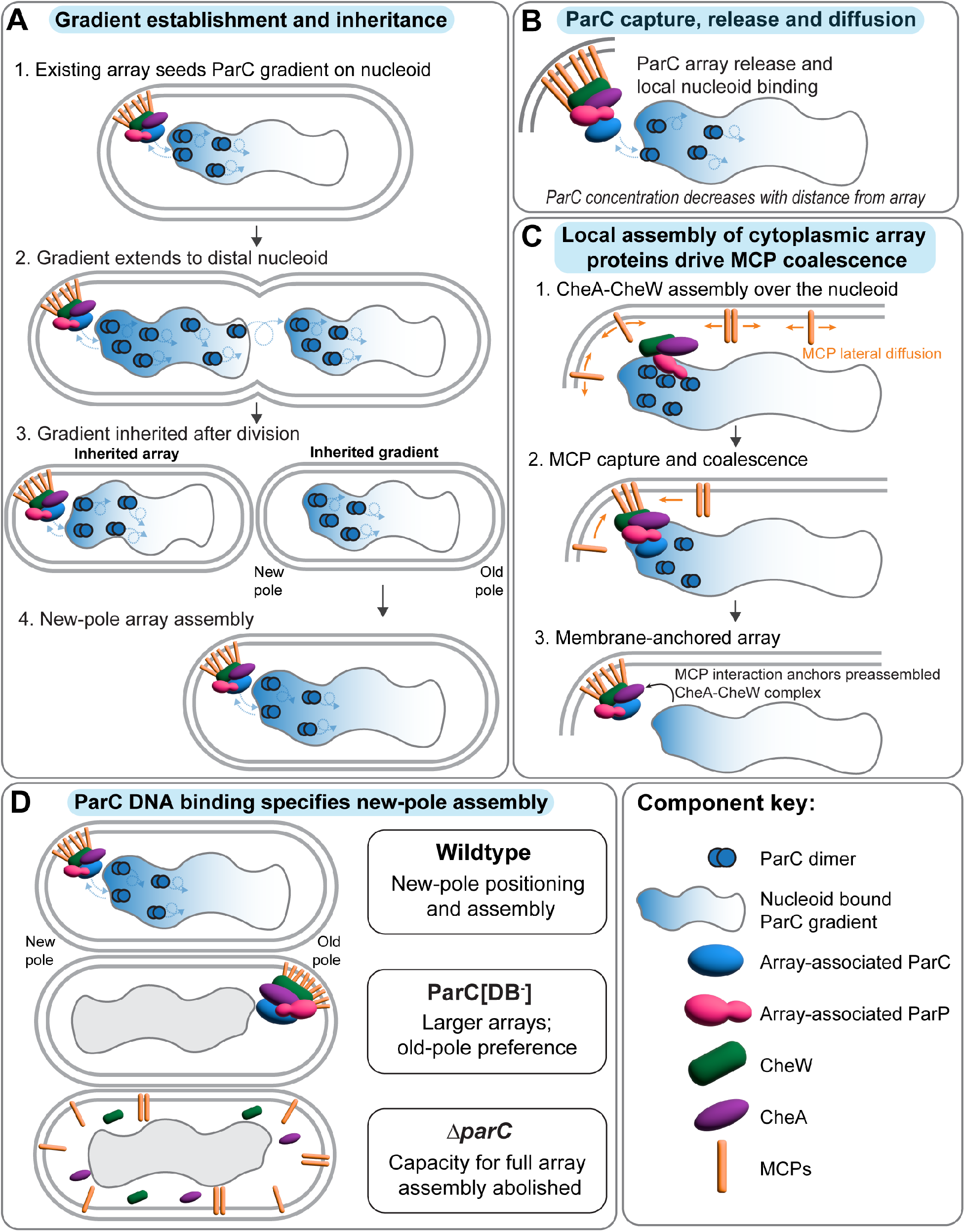
Proposed model for nucleoid-mediated specification of chemotaxis array assembly in *H. neapolitanus*. **a.** Establishment and inheritance of a nucleoid-associated ParC gradient. ParC released from the pre-existing polar array associates with the adjacent nucleoid, generating a distribution that decreases in concentration with distance from the array. During nucleoid segregation and cell division, this gradient extends onto the distal nucleoid. Division produces one daughter that inherits the pre-existing array and another that inherits an asymmetric nucleoid-associated ParC distribution, enriched toward its newly formed pole. This inherited asymmetry directs *de novo* array assembly near the new pole. **b.** Model for gradient generation incorporating single-particle tracking observations. ParC is captured by the array complex, likely through association with ParP. Following release, ParC can bind the proximal nucleoid and undergo restricted diffusion, establishing a concentration gradient that declines away from the array. **c.** Proposed coupling of local cytoplasmic assembly to membrane receptor coalescence. Nucleoid-associated ParC and its adaptor ParP promote local assembly of CheA and CheW near the new pole. Methyl-accepting chemotaxis proteins (MCPs) diffuse laterally within the inner membrane and engage the locally assembled cytoplasmic complex. These interactions promote MCP coalescence and anchor the CheA–CheW complex to the membrane, forming a polar chemotaxis array. **d.** Separation of ParC positioning and assembly functions. Wildtype ParC supports new-pole array assembly. The DNA-binding-defective ParC mutant retains assembly activity but supports larger assemblies with an old-pole preference. Deletion of *parC* severely impairs array assembly, leaving predominantly dispersed receptors or weak subassemblies.

A conceptually related strategy operates in *Rhodobacter sphaeroides*, in which the ParA-like ATPase PpfA uses the nucleoid to organize cytoplasmic chemoreceptor arrays. PpfA positions a single cytoplasmic array near midcell and subsequently two arrays at the quarter positions, thereby promoting inheritance of an array following division^22^. The N-terminal region of the cytoplasmic chemoreceptor TlpT is also required for positioning, identifying TlpT as the cargo-linked partner functionally analogous to ParP^21,36^. These studies established that a ParA-type ATPase can use the nucleoid to organize a cytoplasmic chemosensory cargo. Our findings extend this principle in two important ways: from a cytoplasmic cargo to a membrane-associated one, and from pre-division cargo segregation to post-division spatial specification of *de novo* assembly. Whereas PpfA–TlpT distributes pre-existing cytoplasmic arrays before cytokinesis, ParC–ParP uses nucleoid-derived positional information after division to specify where a new membrane-destined chemosensory array will assemble. Thus, related ParA-family chemotaxis systems can read spatial information from the chromosome yet convert it into fundamentally different cellular outcomes.

Our findings also extend the established framework for ParC-dependent polar organization. In *Vibrio cholerae*, ParC undergoes a cell-cycle-dependent transition from unipolar to bipolar localization before recruitment of chemotaxis proteins to the second pole prior to division, leading to a diffusion-and-capture model for ParC dynamics^6^. The polar landmark HubP provides the molecular basis for ParC recruitment in *Vibrio* species^25^. While HubP is widely distributed across γ-proteobacteria, it is not present in *H. neapolitanus*. Other classical polar markers like DivIVA found in Firmicutes and Actinomycetes, and PopZ or TipN that operate in α-proteobacteria are also not present in *H. neapolitanus*. We find here that the asymmetric nucleoid-associated population of ParC precedes new-pole array formation, and disruption of ParC DNA binding redirects ParC and chemotaxis arrays predominantly toward the old pole.

Therefore, nucleoid association provides the spatial information that distinguishes the new pole from the old pole in *H. neapolitanus*. Additional unidentified polar factors may subsequently stabilize the mature array, and the relative contributions of nucleoid-based positioning and dedicated polar landmarks may vary considerably across ParC-containing species. More broadly, these differences suggest that evolution can couple a conserved ParA-like ATPase module to distinct spatial landmarks to generate species-specific patterns of cellular organization.

The timing of chemotaxis array biogenesis provides an additional layer of spatial control. Whereas PpfA–TlpT segregates cytoplasmic arrays^22^ and the ParC system of *V. cholerae* establishes bipolar organization before division^6^, *H. neapolitanus* initially partitions its pre-existing chemotaxis array asymmetrically. The daughter that fails to inherit this array then assembles a new array specifically at its newly generated pole. This temporal separation between inheritance and *de novo* assembly suggests that the existing array influences where and when the next array forms. One possibility is that the inherited array acts as a sink for array-associated ParC, while cell elongation and division progressively alter the spatial relationship between this sink and the nucleoid of the emerging daughter. The resulting redistribution of ParC between array-bound and DNA-bound states could generate the asymmetric nucleoid-associated population that identifies the new pole. Determining how ParC is retained at an assembled array, how it exchanges between array- and nucleoid-associated states, and how these ATP-mediated dynamics change across the cell cycle will be important for understanding how array inheritance is coupled to spatially restricted *de novo* assembly.

The ParC DNA-binding mutant provides a direct genetic separation between the positioning and assembly roles of ParC (Figure 6D). Loss of ParC severely compromises chemotaxis array assembly, demonstrating that ParC contributes to formation or maintenance of the array itself. By contrast, ParC[DB^−^] retained the ability to support array assembly despite altering its pole preference. ATP-dependent DNA binding of ParC is therefore specifically required for choosing the correct pole prior to assembly, but this function is dispensable for the underlying capacity to assemble an array. While not required for assembly, ParC nucleoid binding may regulate the extent of chemotaxis array assembly. ParC[DB^−^] supported arrays that were larger than those in wildtype cells, consistent with the possibility that partitioning ParC between nucleoid-bound and array-associated states limits the pool available to support array growth. Removing the DNA-bound state may increase the amount of ParC available for recruitment to chemotaxis arrays. Quantitative measurements of ParC partitioning between the nucleoid and array, together with structural analysis of the enlarged assemblies, will be necessary to determine whether nucleoid binding regulates not only where arrays form but also how large they become.

ParP provides the molecular bridge between the positioning and assembly states of ParC. Previous work in *Vibrio parahaemolyticus* showed that ParP links ParC to CheA and stabilizes array-associated CheA^26^, while studies in *V. cholerae* identified distinct ParP interaction domains that couple incorporation into receptor–CheA core units with polar recruitment^27,31^. Our results support a related adaptor function for ParP in *H. neapolitanus* but reveal an additional regulatory activity: ParP stimulates ParC ATPase activity and reduces ATP-dependent ParC association with DNA. The enhanced ATPase activity observed in the presence of DNA suggests preferential regulation of a DNA-engaged ParC state. At first glance, these observations are consistent with a model in which cargo-associated ParP stimulates ATP hydrolysis and promotes local release of ParC from the nucleoid, analogous to cargo-stimulated release mechanisms used by other ParA-family positioning systems^10,37^. However, the spatial organization of ParC argues that this interpretation may be incomplete. In canonical ParAB plasmid segregation and McdAB carboxysome positioning systems, cargo-stimulated ATP hydrolysis produces local depletion of DNA-bound ATPase adjacent to the cargo. In contrast, the ParC nucleoid-associated gradient in *H. neapolitanus* is highest near the developing chemotaxis array. One possibility is that ParP increases the turnover of ParC through its ATPase cycle; ParP could promote nucleotide exchange, ATP-dependent dimerization, or another transition that increases flux through a DNA-binding-competent state. Such a mechanism could reconcile the stimulation of ParC ATPase activity with enrichment of nucleoid-associated ParC near the developing array: array-associated ParP would accelerate ParC cycling, while released or reactivated ParC would rapidly rebind nearby DNA, creating a locally biased population rather than a depletion zone. Determining whether ATP hydrolysis directly triggers ParC release from DNA, how rapidly ParC re-enters a DNA-binding state, and whether array-associated ParP biases these transitions will be essential for defining how the ParC ATPase cycle generates the observed cellular gradient.

Together, our findings reveal how nucleoid-based spatial information can be converted into localized assembly of a membrane-associated signaling complex. ParC occupies separable nucleoid- and array-associated states: its interaction with the nucleoid determines *where* assembly occurs, whereas its interaction with the chemotaxis machinery enables assembly itself. ParP connects these states by linking ParC to the developing cargo and locally regulating its progression through the ATPase cycle. This division of labor provides a mechanism for transmitting positional information from the nucleoid to a defined site at the cell membrane, which in the case of *H. neapolitanus*, is immediately adjacent to the flagellum that the array regulates. More broadly, the findings further establish the bacterial nucleoid as more than a repository for genetic information. It can function as an intracellular coordinate system that specifies where a membrane-associated macromolecular structure is built.

## METHODS

### Media and growth conditions

All *H. neapolitanus* cultures were grown in S-6 medium for Thiobacilli^38^ and incubated at 30 °C, while shaken at 130 rpm in air supplemented with 5% CO_2_. Strains are preserved frozen at -80 °C in 10% DMSO.

### Construct designs and cloning

All constructs were generated using Gibson Assembly and verified by sequencing. Fragments were synthesized by PCR or ordered as a gene fragment (Twist Bioscience). Constructs contained ∼715-1000 bp in length of flanking DNA upstream and downstream from the targeted insertion/mutation site to promote homologous recombination at the target genomic loci. Cloning of plasmids was performed in chemically competent *E. coli* Top10 cells. Fluorescent fusions to the proteins of interest were added to the indicated termini with a GSGSGS linker between the two proteins. The ParP-sandwich-mTQ had the mTurquoise fluorophore inserted within the ParP IDR with GSGSGS linkers flanking either end of the fluorophore connecting it to the ParP protein.

### Multiple sequence alignments

ParA ATPase amino acid sequences were collected through BLASTp analysis against *H. neapolitanus* ParC. Multiple sequence alignments (MSAs) were performed using Clustal Omega^39^ and were viewed using Snapgene (8.2.2).

### Fluorescence Microscopy

All live-cell microscopy used exponentially growing cells (OD_600_ ∼0.1-0.14). A 4 µL aliquot from the exponential culture was plated onto a 1.5% UltraPure agarose (Invitrogen) + S6 imaging pad and transferred to a 35 mm glass-bottom dish (MatTek). Images were acquired using NIS Elements software on the Nikon TI2-E inverted microscope with a 100x objective lens, SOLA LED light source, and Hamamatsu camera. Chemotaxis subunits were captured using CFP (for mTQ fluorophores), GFP (for mNG fluorophores), or YFP (for mNG in dual-labelled strains).

### Long-term timelapse microscopy

Preparation of cells is the same as still images. Imaging dish and cells are pre-incubated on the microscope for a minimum of 30 minutes at 30°C and 5% CO_2_. Tokai Hit Incubation System is used to control temperature, CO_2_ concentration, and humidity. Videos were taken as one frame per 2.5-5 minutes over ∼12 hours.

### pET15b induction

Plasmids were transformed into BL21 Arctic Expression *E. coli* cells. One colony is grown to an OD_600_ 0.5-0.7, then induced with titrated amounts of IPTG (100 µM, 250 µM, 500 µM, 750 µM, and 1mM) at 16°C and 200 rpm for 16h. Cells were then imaged. 500 µM and 750 µM IPTG concentrations were DAPI stained at 20 µg/mL for 15 minutes and imaged.

### Protein Structure prediction

Protein structure prediction models were generated using AlphaFold3 (AF3)^39^ using sequences corresponding to accession numbers: WP_290676804 (ParC, *Hn*), and WP_012823608 (ParP, *Hn*). Models were accessed on June 16, 2026 (Figure 2A, 6B, Supplement Figure 5B-D, 5C-D), September 8, 2026 (Figure 6A, Supplement Figure 4E-H). ParC models were predicted as a dimer, with complementary DNA strands, 2 Mg^2+^ ions, and 2 ATP molecules.

For each ParC and ParP model, we selected the docked models based on the ipTM scores and their similarity to previously resolved ParA-like ATPase and partner protein structures. Structures were visualized using PyMOL (Version 4.6.0).

The predicted local distance difference test (pLLDT) is displayed in AF3 to estimate the confidence of structural positioning of individual amino acids in a protein structure. The pLLDT scores are represented based on a 0-100 scale through coloring. A pLDDT score >90 is the highest confidence category, the most accurate prediction of the protein, and is depicted by dark blue coloring. When the pLDDT score is >70, the amino acids will be colored light blue, and some side chains may be mispositioned, but it still represents a confident structure. Lower pLDDT scores are represented in orange and yellow and depict low-confidence structures.

### Expression and Purification of SUMO-ParC

Wild-type ParC and the ParC DB mutant were expressed as N-terminal His-SUMO fusions in *E. coli* BL21(DE3) using pET15b. Cells were grown in LB containing 100 μg/mL carbenicillin, and protein expression was induced with 100 μM IPTG at OD_600_ 0.5–0.7 for 16 h at 16 °C. Harvested cell pellets were stored at −80 °C.

Cell pellet from 500 mL culture was resuspended in 30 mL lysis buffer (50 mM Tris, 300 mM KCl, pH 8.0, 10% glycerol, 5 mM β-mercaptoethanol (BME), one protease inhibitor tablet, supplemented with 30 mg lysozyme, and incubated on ice for 10 min. Cells were further lysed by sonication (50% power, 10-s pulses with 20-s intervals for 10 min). Lysates were clarified by centrifugation (15,000 × *g*, 30 min, 4 °C) and filtered through a 0.45-μm filter. The supernatant was purified using a 5-mL HisTrap column (Cytiva), washed with 5 column volumes of 2.5% Buffer B (Buffer A supplemented with 500 mM imidazole), followed by 5% Buffer B, and eluted with a 5–100% Buffer B gradient. Pooled fractions were further purified by size-exclusion chromatography on a HiLoad 16/600 Superdex 200 pg column equilibrated with Buffer A. Purified protein fractions were concentrated, filtered (0.45 μm), and stored at −80 °C.

### Expression and purification of ParP and ParP-SUMO^SW^

SUMO-ParP and ParP-SUMO^SW^ were expressed in *E. coli* BL21(AE) cells using the pET11b vector. Protein expression was induced with 500 μM IPTG at an OD₆₀₀ of 0.5–0.7 for 4 h at 37 °C. Cells were harvested by centrifugation, and pellets were stored at −80 °C until purification.

Cell pellets from 500 mL of culture were resuspended in 30 mL of Buffer A (50 mM Tris-HCl, pH 8.0, 300 mM KCl, 10% glycerol, and 5 mM BME) supplemented with protease inhibitors.

Lysozyme (30 mg) was added, and cells were lysed by sonication at 50% power (10-s pulses with 20-s intervals) for 7 min. The lysate was clarified by centrifugation at 15,000 × *g* for 30 min and filtered through a 0.45-μm filter. The clarified lysate was loaded onto a 1 mL HisTrap column and washed with Buffer A containing 5% Buffer B, followed by 8% Buffer B. Bound proteins were eluted using an 8–100% Buffer B gradient on an ÄKTA pure system. Buffer B consisted of 50 mM Tris, 300 mM KCl, pH 8.0, 500 mM imidazole, 10% glycerol, and 5 mM BME. Pooled fractions containing His-SUMO-ParP were diluted to reduce the imidazole concentration to below 100 mM. Ulp1 protease was added to the ParP sample at a 1:100 (v/v) enzyme-to-substrate ratio and incubated for 1 h at room temperature, followed by overnight incubation at 4 °C with gentle shaking to cleave the His-SUMO tag. ParP-SUMO^SW^ was not treated with Ulp1. Both proteins were further purified by size-exclusion chromatography using a HiLoad 16/600 Superdex 75 pg column (GE Healthcare) equilibrated with Buffer A. Peak fractions were pooled, concentrated, and stored at −80 °C.

### DNA-binding assay

Electrophoretic mobility shift assays (EMSAs) were performed in a 10-μL reaction volume containing buffer (50 mM Tris, 300 mM KCl, pH 8.0, 10% glycerol, 5 mM BME), 5 mM MgCl₂, 1 mM ATP, SUMO-ParC or its mutants at the indicated concentrations, and 10 nM pUC19 plasmid DNA. Where indicated, ParP was included at the specified concentrations. Reactions were incubated for 30 min at 23 °C. Following incubation, 1 μL of DNA loading dye was added, and samples were resolved on a 1% agarose gel prepared in TAE buffer containing ethidium bromide. Electrophoresis was performed at 100 V for 60 min, and DNA bands were visualized using a LI-COR Odyssey imaging system.

### ATPase assay

ATPase activity was measured using the EnzChek Phosphate Assay Kit (Thermo Fisher Scientific). Reactions (10 μL) contained buffer (50 mM Tris, 300 mM KCl, pH 8, 10% glycerol, and 5 mM BME), 5 mM MgCl₂, 0.1 mg/mL sonicated salmon sperm DNA, and protein. The reaction mixtures were incubated at room temperature for 10 minutes, followed by the addition of 80 μL of EnzChek assay solution and a further 5-minute incubation. Reactions were initiated by adding 10 μL of 10 mM ATP (1 mM final concentration). The final reaction volume was 100 μL, with DNA and protein diluted 10-fold. Protein concentrations indicated in the plots represent the final assay concentrations. Absorbance at 360 nm was monitored every 2.5 minutes for 160 minutes with continuous shaking using a SpectraMax iD3 plate reader. Phosphate release was quantified using a phosphate standard curve. ATPase rates were determined from the slopes of linear fits to the data collected during the first 90 minutes.

### Bacterial two-hybrid assay

Protein-protein interactions were assessed by cloning proteins of interest into pKT25, pKNT25, pUT18, and pUT18C vectors, fusing them to T25 or T18 fragments of *Bordetella pertussis* adenylate cyclase (CyaA). All plasmid combinations tested are listed in Table S1.

Chemically competent *E. coli* BTH101 (*cya-99*) cells were prepared fresh on the day of each co-transformation. An overnight culture of BTH101 cells was diluted 1:100 into LB media and grown at 37°C with shaking at 220 rpm to an OD_600_ of 0.2-0.4. Cells were pelleted, washed, and resuspended in cold 50 mM CaCl_2_ and incubated on ice for 30 minutes.

For co-transformation, 1 µL of each plasmid (>40 ng/µL) was added to 50 µL of competent cells. Cells were incubated on ice for 20 minutes, then heat-shocked at 42°C for 1.5 minutes, and returned to ice for 1 minute. 950 µL of LB was added, and cells recovered at 37°C with shaking at 220 rpm for 1 hour. Then cells were pelleted and resuspended in residual supernatant, and plated with LB supplemented with 100 µg/mL ampicillin, 50 µg/mL kanamycin, and 1% glucose. Selection plates were incubated at 30°C for 24 hours then held at room temperature for an additional 24 hours.

For interaction assays, 10-20 colonies from each co-transformation were inoculated into 3 mL LB with 100 µg/mL ampicillin and 50 µg/mL kanamycin, with 0.5 mM IPTG and grown overnight at 30°C with rotation. 3 µL of overnight culture was spotted on MacConkey agar (lactose) plates with 100 µg/mL ampicillin, and 50 µg/mL kanamycin. Plates were incubated at 30°C for 24 hours and imaged. Interactions were scored visually by colony color: red colonies indicated a positive interaction, white/pale colonies indicated no interaction. Strains co-expressing the leucine zipper domains of GCN4 fused to T25 and T18 (pKT25-zip and pUT18C-zip) are a positive control, and strains with the empty vector (pKT25-linker / pUT18C-linker) served as the negative control.

### Nucleoid compaction assay

Cells were grown and collected as previously described (see Media and Growth Conditions) at an OD between 0.05-0.1 and treated with 50 µM of ciprofloxacin for 24 hours. Cells were washed with S6 media and pelleted at 5000xg for 5 minutes. Cells were then stained with 2 µg/mL of DAPI for 25 minutes and imaged (in accordance with Fluorescence Microscopy methods).

### Single-molecule fluorescence microscopy

*Hn* cells with PAmCherry fluorescent fusions were grown and collected as previously described (see Media and Growth Conditions). Once colony was grown for another 20 hours in 5 mL of S6 media before being used for imaging. Imaging pads were made using 1.5% (w/v) agarose in S-6 media. Large (22 × 40 mm) and small (22 × 22 mm) coverslips (Fisher Scientific) were plasma-etched in argon for 15 min before use. To image, a 4 – 5 μL aliquot of cells was loaded onto an imaging pad, allowed to settle for 10 – 15 min, then sandwiched with two coverslips and imaged. Cells were imaged with a home-built single-molecule fluorescence Olympus IX71 microscope equipped with a 100×, 1.4 numerical aperture, oil-immersion objective. For single-molecule tracking, 60-ms pulses of a 405-nm laser (Coherent Cube 405-100; 7.8 W/cm^2^) were used for photoactivation, and a 561-nm laser (Coherent-Sapphire 561-50; 1.4 kW/cm^2^) was used for imaging. Fluorescence emission was passed through an appropriate dichroic beamsplitter and emission filter, and 4000 – 5000 imaging frames were collected continuously at a rate of 33.33 Hz on a Hamamatsu ORCA-Quest 2 qCMOS camera. Samples were imaged for 1 hour before discarding and loading a new sample.

### Microscopy Quantification

### Cell segmentation

A vit_b model from Segment Anything for Microscopy was adapted through manual training using 10 manually segmented fields of view^40^. Results of automatic instance segmentation were refined manually through Napari graphical user interface^41^.

### Fluorescent focus detection

Focus detection was performed with a Python library adapted from previously published workflow^42,43^. This code is available on GitHub, including precise parameters passed to each function. Prior to detection, the intensity threshold was determined using a variation on the 1.5 × IQR rule for outlier detection. The formula was:

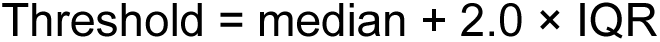

The median and IQR were taken over fluorescent intensities of preprocessed foreground pixels. We then called the scikit-image *feature.blob_log* function, which implements Laplacian of Gaussian method, where Gaussian blurs with kernels of various sizes are used to identify regions that spatial second derivative of intensity is high, indicating a focus. Both the sum of all intensities of pixels inside the focus, and the peak intensity inside the focus were recorded.

### Cell mapping

To map the relative focus location of a focus within the cell, we began by fitting basis splines to the contour of the cell mask. The outline located cell poles. To compute the cell midline, a ray was drawn from the cell centroid to the estimated pole. For many angles *θ* between 0 and *π*, that ray was rotated about the centroid by *θ*, both clockwise and counterclockwise, producing two rays pointing above and below the pole. The midpoint between the two points where those rays intersect the outline of the cell was on the midline, and this series of points was fit with a basis spline.

We used the cell midline to describe the location of foci in the longitudinal position *l’* along the midline (following the colicoords system) and orthogonal distance from the midline^44^. The sign of *l*′ is arbitrary. To define a similar coordinate with uniform meaning, we designated polarity as the sign of the mean *l*′ across foci in a given cell, and multiplied each *l*′ by that value, yielding *l*. In the case of a cell with one focus, the positive *l* direction is towards the pole with that focus.

### Focus visualization

To visualize the distribution of foci, we plotted the length of each cell versus the longitudinal position of its foci. Data was colored by probability density at the corresponding point according to Gaussian kernel density estimation.

### Order of formation histogram

To examine if one fluorescently labelled protein formed earlier in the cell cycle, we grouped foci by the protein visualized. Each group’s foci were filtered for foci in the lowest quartile of distance from the cell pole, and a histogram was constructed that indicates the distribution of parent cell lengths in the population of foci.

### Colocalization analysis

Through ImageJ (1.54p) dual-labelled cell images were split into individual channels. We used the “subtract background” feature using a 50-pixel rolling ball radius^45^. We then used the colocalize tool and tested the two fluorescent proteins using Pearson’s correlation coefficient (PCC). The PCC value across multiple fields of view and 3 biological replicates was calculated.

### Kymographs

To visualize the spatiotemporal distribution of fluorescence along the daughter cell, intensity profiles were extracted along the cell’s long axis at each time point. For each frame, distance and fluorescence intensity values were recorded as paired measurements, with the number of measurements per time point varying as the cell grew. Data from all time points were compiled into a tidy three-column table (Time, Distance, Intensity) by concatenating the profile from each frame.

Kymographs were rendered as two-dimensional heatmaps in which the x-axis represents time and the y-axis represents distance from the pole that forms the positioned array in wild-type cells (the new pole for assembling arrays, and the old pole for already-inherited arrays).

Fluorescence intensity was encoded by color using the viridis colormap. Blank regions in the upper portion of the plot at earlier time points reflect the shorter cell lengths of newborn cells.

### Single-molecule image processing and data analysis

#### Localization and tracking

Single molecules were detected and localized using Fiji’s built-in TrackMate plugin^46^. Molecules were detected using the LoG detector with permissive initial settings: threshold = 0.2, radius = 7.75 px (379 nm), and allowing subpixel localization. Then, true detections were isolated using an SNR and contrast filter values of 0.2 and 0.01, respectively. Localizations were linked using the LAP tracker with a max linking distance of 10 pixels. Gap closing was allowed for particles within 5 pixels and 2 frames. To correct for over-tracking or mis-linking, only tracks with more than 4 localizations and fewer than 50 localizations were considered for further analyses. Furthermore, camera noise interfered with localizations at the edges of each field of view; therefore, tracks associated with cell masks within 20 pixels of the image border were not used for analysis.

### Diffusion coefficient calculations

Each trajectory was independently analyzed to determine the trajectory-averaged apparent diffusion coefficient, *D*_app_, from the slope of the mean-squared displacement (MSD, ⟨*r*^2^⟩) as a function of time lag (*τ*) curve. Equation 1 describes the modified 2D diffusion model that was used, where the additional term, 4*σ*^2^, accounts for motion blurring due to particle positions being averaged over camera integration times^47^.

Equation 1:

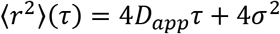

The MSD was calculated for the first two *τ* values and fit using a weighted least-squares fit (*scipy.optimize.curve_fit*) to Equation 1. Negative fit values for *D*_app_ or *σ* were rejected, and fits with an *R*^2^ ≤ 0.75 were also rejected. The distribution of *D*_app_ values was fit to a Gaussian Mixture Model (*sklearn.mixture.GaussianMixture*) with either 2 or 3 components, each with an average *D*_app_, a standard deviation, and a population weight.

### Localization heatmaps

Localization heatmaps were generated from localization coordinates and cell masks using the Python *spideymaps* package (https://github.com/BiteenMatlab/spideymaps) as described previously^43^. Briefly, each cell was first skeletonized to determine the midline along the long axis of the cell and to separate out the polar regions. The Cartesian coordinates of each localization, (*x, y*), were re-parameterized into a three-coordinate system, (*r*, *l*, *ϕ*), where *r* is the radial distance from the midline, *l* is the distance projected onto the midline, and *ϕ* is the angle relative to the midline in the polar regions. *r* and *l* were divided by the average cell width and length, respectively, to determine relative coordinates (*r_rel_, l_rel_, ϕ*), allowing for comparisons between multiple cells. Individual localizations were assigned bins according to these relative coordinates.

Since ParC tends to be localized to one cell pole, final representative heatmaps were created by aligning each cell such that the side with more localizations (the dominant side) is placed on the right-hand side. Localization counts and associated bin areas were summed for each cell across all cells, and the resultant heat maps were symmetrized across the long axis. Each bin in the representative heatmap was therefore populated as the ratio of two-fold symmetrized localization densities with respect to the average density. That is, colormap values > 1 signify enrichment, while values < 1 represent depletion relative to the average localization density.

## ACKNOWLEDGMENTS

We thank Chris Azaldegui for assistance with image analysis, Babli Adhikary for help with video annotation and editing, Aaron Wyman for helpful discussions and mentorship, and Lyle Simmons and Matt Chapman for valuable feedback as members of J.K.P.’s thesis committee. We also thank members of the Vecchiarelli lab, and members of the MCDB department for helpful discussions and feedback.

This work was supported by the National Institute of General Medical Sciences of the National Institutes of Health to J.S.B. (Award # R01-GM144731) and A.G.V. (Award # R35-GM152128).

## AUTHOR CONTRIBUTIONS

Conceptualization: J.K.P. and A.G.V.; Investigation: J.K.P., H.M.S, L.A.W., L.T.P.; Data Analysis and Figures: J.K.P., H.M.S., L.A.W., G.M.S. and A.G.V.; Software: G.M.S.; Supervision and Funding Acquisition: J.S.B. and A.G.V.; Writing—original draft: J.K.P. and A.G.V.; Writing— review and editing: J.K.P., H.M.S., L.A.W., G.M.S., J.S.B. and A.G.V.

## DECLARATION OF GENERATIVE AI AND AI-ASSISTED TECHNOLOGIES IN THE MANUSCRIPT PREPARATION PROCESS

During the preparation of this work, the authors used ChatGPT-6.2 Astra (OpenAI) for literature review and sentence level editing of prose. After using this tool, the authors reviewed and edited the content as needed and take full responsibility for the content of the publication.

