## Supplementary Information for "Nucleoid-associated ParC gradients direct pole-specific assembly of a membrane-destined chemotaxis array"





#### SUPPLEMENTAL INFORMATION

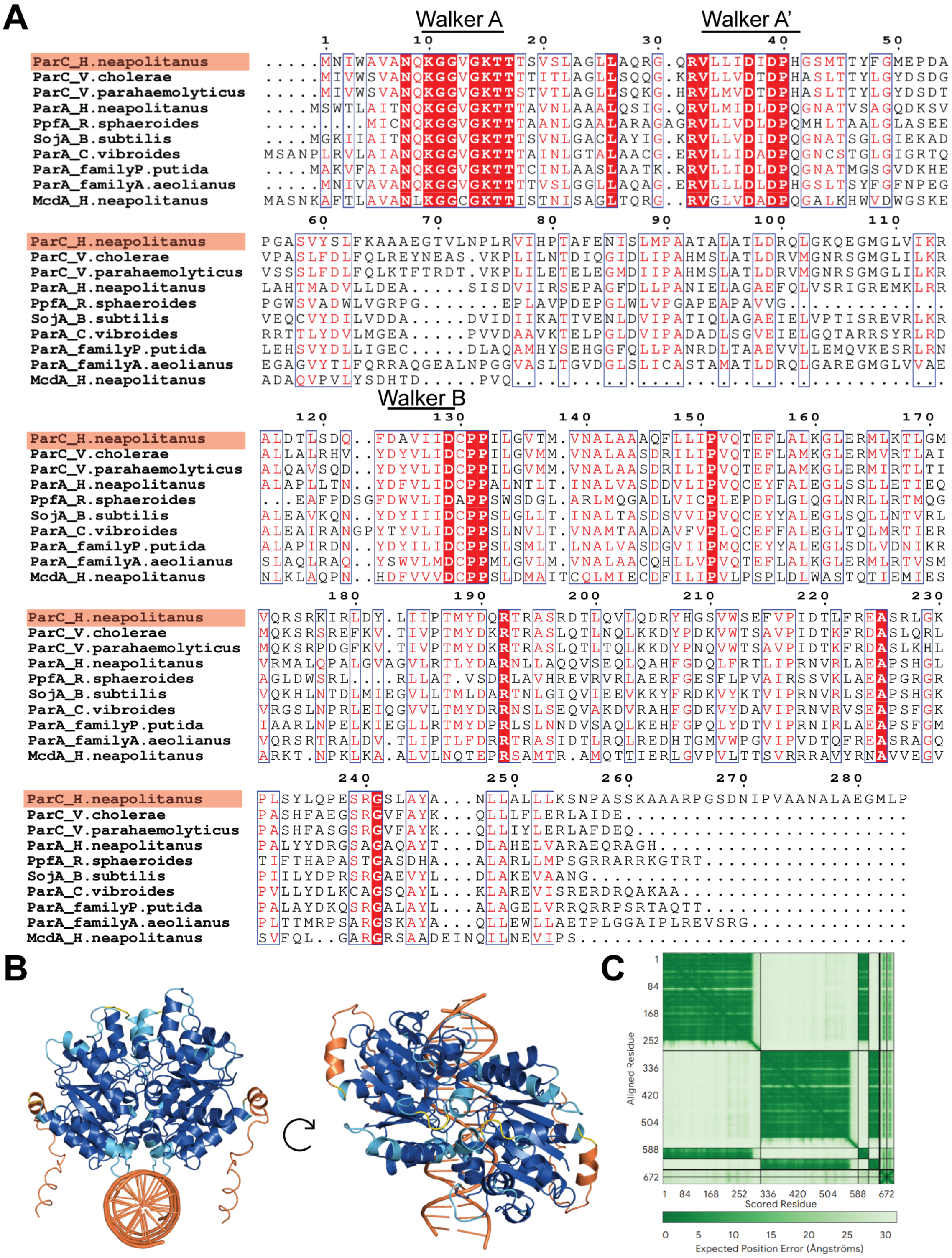



**Figure S1. A.** Multiple Sequence Alignment of multiple ParA family proteins. Sequences were aligned using ClustalW and visualized with ESPript 3.0 (Robert and Gouet, 2014). **B.** AF3-predicted protein structure of ATP-bound ParC dimer with non-specific DNA from Figure 2A and 3A in pLLDT confidence colors (>90, dark blue; >70, light blue; >50, yellow; <50, orange). **C.** PAE plot for the top-ranked AF3 model. Dark green indicates a higher confidence (low error), whereas white indicates low confidence (≥ 30 Å).

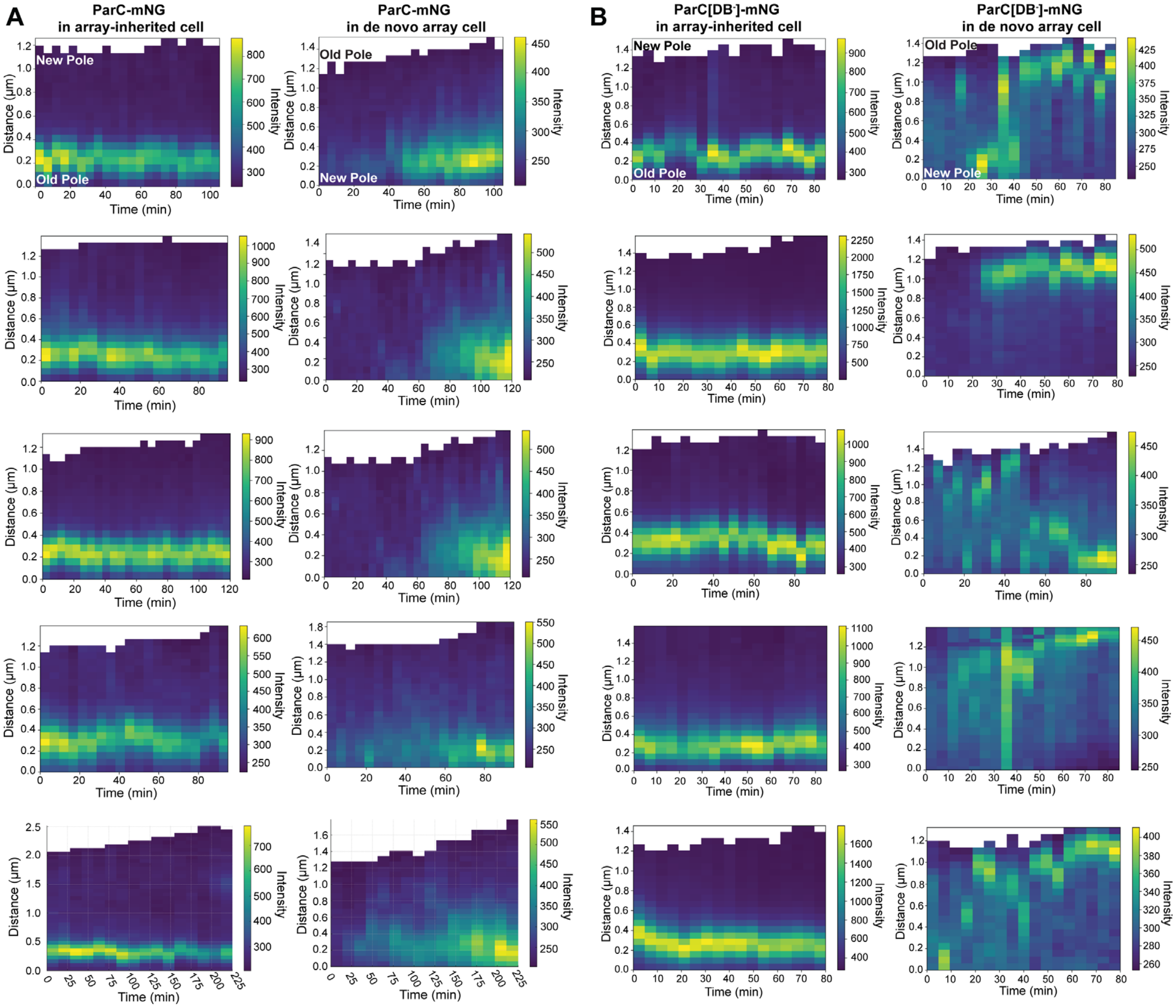


**Figure S2. A.** Replicate kymographs of ParC dynamics after cell division in the inherited-array cell (left) and the *de novo* array cell (right). **B.** Replicate kymographs of ParC[DB$^-$] dynamics after cell division in the inherited array cell (left) and the *de novo* array cell (right).

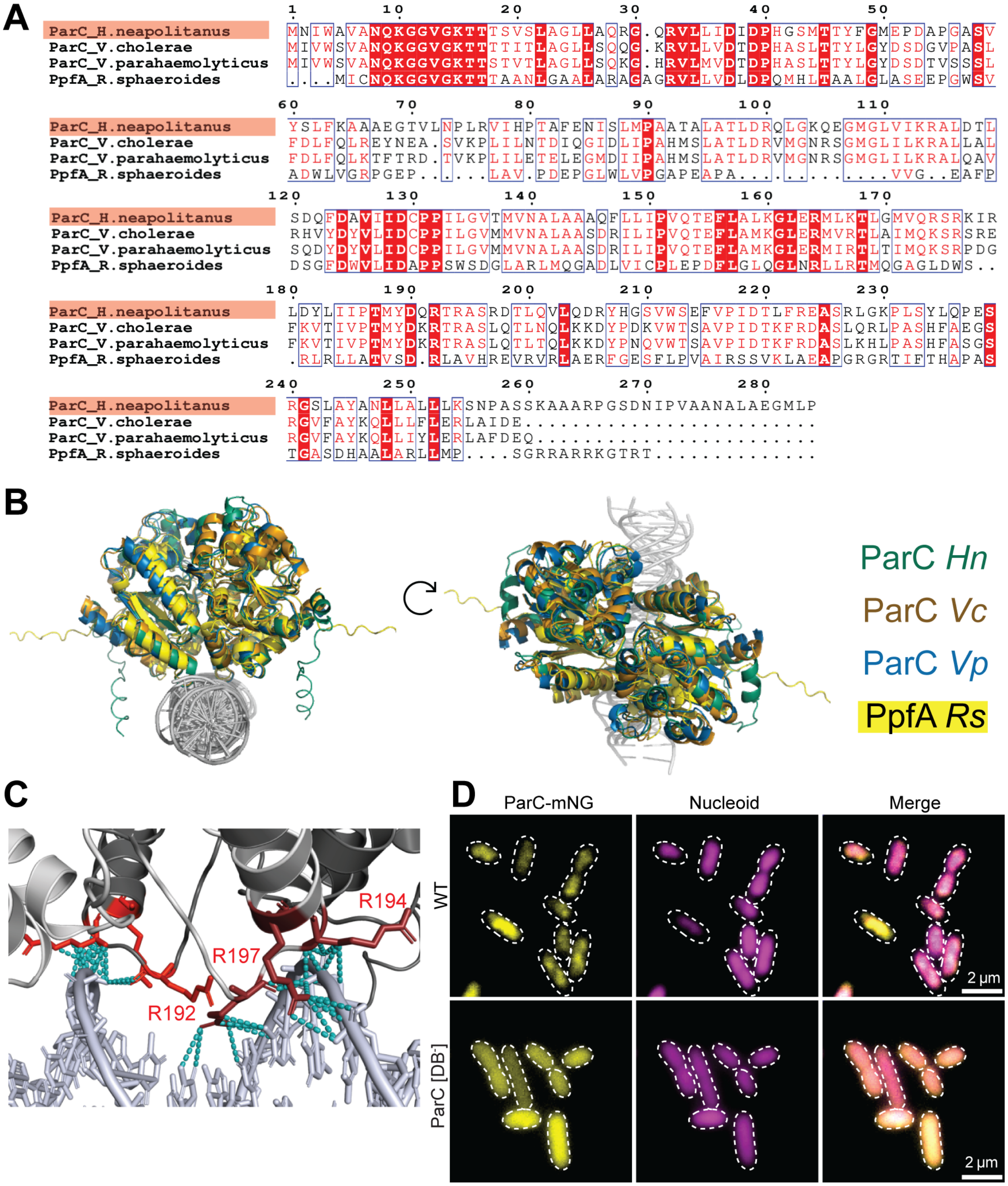



**Figure S3. A.** Multiple sequence alignment of chemotaxis positioning ParA-like ATPases. **B.** Alignment of AF3-predicted protein structures for ParC *Hn* (WP_012823607), ParC *Vc* (WP_416922278), ParC *Vp* (WP_140104432), PpfA *Rs* (CAD32758). All AF3 structures have the same non-specific DNA sequence, 2 ATP molecules and 2 $Mg^{2+}$ molecules. **C.** Zoom-in of AF3-predicted structure of ATP-bound ParC dimer (dark grey) bound to non-specific DNA (light grey). Residues R192, R194, and R197 on each ParC subunit are highlighted red. Dashed cyan lines indicate predicted electrostatic interactions (≤4.0 Å) between the arginine residues and the DNA. **D.** *E. coli* cells expressing ParC-mNG, reproduced from Figure 2, and ParC[DB$^-$]-mNG. Scale bar, 2 µm.

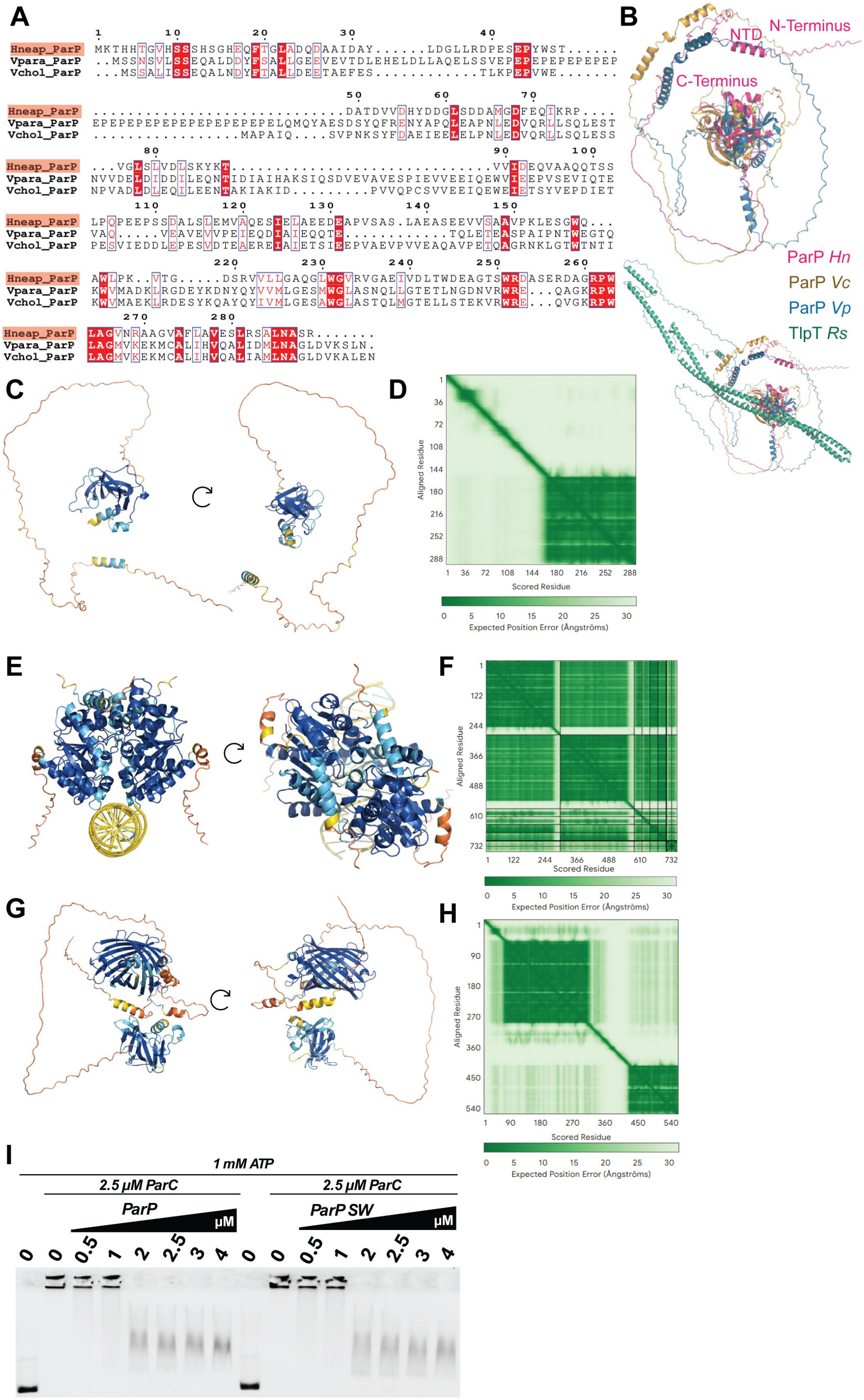

A
1 10 20 30 40
Hneap_ParP MKTHHTGVHSSSHSGHEQFTGLADQDAAIDAY......LDGLLRDPESEPYWST......
Vpara_ParP ..MSSNSVLSSEQALDDYFSALLGEEVEVTDLEHELDLLAQELSSVEPEPEPEPEPEPEP
Vchol_ParP ...MSSALISSEQALNDYFTALLDEETAEFES............TLKPEPVWE.......
50 60 70
Hneap_ParP .............................DATDVVDHYDDGLSDDAMGDFEQIKRP....
Vpara_ParP EPEPEPEPEPEPEPEPEPEPELQMQYAESDSYQFRENYAPQLEAPNLEDVQRLLSQLEST
Vchol_ParP .................MAPAIQ....SVPNKSYFDAEIEELELPNLEDVQRLLSQLESS
80 90 100
Hneap_ParP ...VGLSLVDLSKYKT..............................VVIDEQVAAQQTSS
Vpara_ParP NVVDELDIDDILEQNTIDIAIHAKSIQSDVEVAVESPIEVVEEIQEWVIEEPVSEVIQTE
Vchol_ParP NPVADLDLEQILEENTAKIAKID.........PVVQPCSVVEEIQEWEIETSYVEPDIET
110 120 130 140 150
Hneap_ParP LPQPEEPSSDALSLEMVAQESIELAEEDEAPVSAS.LAEASEEVVSAAVPKLESGWQ...
Vpara_ParP VAQ.....VEAVEVVPEIEQDIAIEQQTE............TQLETEASPAIPNTWEGTQ
Vchol_ParP PESVIEDDLEPESVDTEAEREIAIETSIEEPVAEVPVVEAQAVPETQAGRNKLGTWTNTI
220 230 240 250 260
Hneap_ParP AWLPK..VTG.....DSRVVLLGAQGLWGVRVGAEIVDLTWDEAGTSWRDASERDAGRPW
Vpara_ParP KWVMADKLRGDEYKDNYQYVVMLGESMWGLASNQLLGTETLNGDNVRWRE...QAGKRPW
Vchol_ParP KWVMAEKLRDESYKQAYQYIVMLGESAWGLASTQLMGTELLSTEKVRWRE...QVGKRPW
270 280
Hneap_ParP LAGVNRAAGVAFLAVESLRSALNASR.......
Vpara_ParP LAGMVKEKMCALIHVQALIDMLNAGLDVKSLN.
Vchol_ParP LAGMVKEKMCALIHVQALIAMLNAGLDVKALEN
B
N-Terminus
NTD
C-Terminus
ParP *Hn*
ParP *Vc*
ParP *Vp*
TlpT *Rs*
C
D
Aligned Residue
1 36 72 108 144 180 216 252 288
1 36 72 108 144 180 216 252 288
Scored Residue
0 5 10 15 20 25 30
Expected Position Error (Ångströms)
E
F
Aligned Residue
1 122 244 366 488 610 732
1 122 244 366 488 610 732
Scored Residue
0 5 10 15 20 25 30
Expected Position Error (Ångströms)
G
H
Aligned Residue
1 90 180 270 360 450 540
1 90 180 270 360 450 540
Scored Residue
0 5 10 15 20 25 30
Expected Position Error (Ångströms)
I
1 mM ATP
2.5 µM ParC
2.5 µM ParC
ParP
µM
ParP SW
µM
0 0 0.5 1 2 2.5 3 4 0 0 0.5 1 2 2.5 3 4

**Figure S4. A.** Multiple sequence alignment of ParP orthologs: ParP *Hn* (WP_012823608), ParP *Vc* (WP_148525969), ParP *Vp* (WP_088581970). **B.** AF3-predicted protein structures of ParP *Hn* (pink)*,* ParP *Vc* (yellow), ParP *Vp* (blue) aligned (top), and with TlpT *Rs* (WP_443211575, green) (bottom). **C.** AF3-predicted protein structure of ParP from Figure 6A. Proteins shown in pLDDT confidence colors (>90, dark blue; >70, light blue; >50, yellow; <50, orange) in two orientations. **D.** PAE plot for the top-ranked AF3 model from C. **E.** AF3-predicted protein structure of ATP-bound ParC dimer with non-specific DNA, two ParP NTD fragments, 2 ATP molecules, and 2 $Mg^{2+}$ molecules from Figure 6B, in pLDDT confidence colors (>90, dark blue; >70, light blue; >50, yellow; <50, orange). **F.** PAE plot for the top-ranked AF3 model from E. Dark green indicates a higher confidence (low error), whereas white indicates low confidence (≥ 30 Å). **G.** AF3 predicted protein structure of ParP sandwich-mTQ used in Figure 5H, L. Proteins shown in pLDDT confidence colors in two orientations. **H.** PAE plot for the top-ranked AF3 model from G. **I.** EMSA incubating 2.5 μM ParC with an increasing concentration of purified ParP or ParP sandwich (SW) and a non-specific DNA substrate (pUC19 – 2.7 kb), in the presence of 1 mM ATP.

**Table S1**. Plasmids, Related to the Experimental Procedures

| Plasmid | Genotype/Description | Reference/Source |
| --- | --- | --- |
| **Basic Plasmids** | | |
| pET15b | Overexpression plasmid, T7 promoter, $Amp^R$ | Novagen |
| pKT25 | Plasmid for N-terminal fusion of T25 fragment for adenylate cyclase, $Kan^R$ | Karimova et al., 1998 |
| pKNT25 | Plasmid for C-terminal fusion of T25 fragment for adenylate cyclase, $Kan^R$ | Karimova et al., 1998 |
| pKT25-zip | pKT25 plasmid with leucine zipper fused to N-terminus of T25 fragment for adenylate cyclase, $Kan^R$ | Karimova et al., 1998 |
| pUT18 | Plasmid for C-terminal fusion of T18 fragment for adenylate cyclase, $Amp^R$ | Karimova et al., 1998 |
| pUT18C | Plasmid for N-terminal fusion of T18 fragment for adenylate cyclase, $Amp^R$ | Karimova et al., 1998 |
| pUT18C-zip | pUT18C plasmid with leucine zipper fused to N-terminus of T18 fragment for adenylate cyclase, $Amp^R$ | Karimova et al., 1998 |
| **Plasmids used in this study** | | |
| pLT05 | *ΔParC,* $Spect^R$ | Pulianmackal et al., 2023 |
| pLT54 | *CheY-mNG* at native locus, $Kan^R$ | Pulianmackal et al., 2023 |
| pJKP10 | *ParC-mNG* at native locus, $Tet^R$ | This study |
| pJKP11 | *ΔParP*, $Kan^R$ | This study |
| pJKP13 | *mTQ-CheW* at native locus, $Carb^R$ | This study |
| pJKP19 | *MCP3-mTQ (HNEAP_RS05645)* at native locus, $Cm^R$ | This study |
| pJKP20 | *MCP4-mTQ (HNEAP_RS07750)* at native locus, $Cm^R$ | This study |
| pJKP21 | *MCP1-mTQ (HNEAP_RS02340)* at native locus, $Cm^R$ | This study |
| pJKP23 | *ParC-mNG* $[DB^-]$ at native locus, $Tet^R$ | This study |
| pJKP24 | pET15b bearing His-SUMO ParC | This study |
| pJKP26 | *ParP sandwich-mTQ* at native locus, $Kan^R$ | This study |
| pJKP27 | *ParC-PAmCherry* | This study |
| pJKP28 | *ParC* $[DB^-]$*-PAmCherry* | This study |
| pJKP31 | *ParP sandwich-mTQ* into ParC-mNG strain, $Kan^R$ | This study |
| pJKP32 | pET15b bearing *ParC-mNG* $[DB^-]$, $Carb^R$ | This study |
| pJKP33 | pET15b bearing *ParC-mNG,* $Carb^R$ | This study |
| pJKP35 | pKNT25 bearing *ParC,* $Kan^R$ | This study |
| pJKP36 | pKT25 bearing *ParP*, $Kan^R$ | This study |
| pJKP37 | pUT18C bearing *ParP*, $Carb^R$ | This study |
| pJKP38 | pUT18C bearing *CheW,* $Carb^R$ | This study |
| pJKP39 | pKT25 bearing *CheW,* $Kan^R$ | This study |
| pJKP40 | pUT18 bearing *CheY*, $Carb^R$ | This study |
| pJKP41 | pKNT25 bearing *CheY*, $Kan^R$ | This study |
| pJKP43 | pKNT25 bearing *ParP,* $Kan^R$ | This study |
| pJKP44 | pUT18C bearing *CheA,* $Carb^R$ | This study |
| pJKP45 | pUT18 bearing *ParP*, $Carb^R$ | This study |

| | | |
| --- | --- | --- |
| pJKP46 | pUT18 bearing *ParC*, $Carb^R$ | This study |
| pJKP47 | pKT25 bearing *CheA*, $Kan^R$ | This study |
| pHS22 | pET11b bearing His-SUMO-ParP | This study |
| pHS29 | pET11b bearing His-SUMO-ParP SW (His-SUMO between A50 and T51 of *Hn* ParP | This study |
| pHS30 | pET15b bearing His-SUMO-ParC $DB^-$ | This study |

**Table S2**. Strains, Related to the Experimental Procedures

| Strain | Genotype/Description | Reference/Source |
| --- | --- | --- |
| ***E. coli*** | | |
| Top10 | Competent cells for plasmid replication | Thermofisher |
| BTH101 | $cya^-$ reporter for bacterial two hybrids | Karimova et al., 1998 |
| BL21 (AE) | Strain improves expression and solubility of recombinant proteins for purification | Agilent |
| ***H.neapolitanus*** | | |
| *H. neapolitanus c2* | | |
| Hn289 | C2 *CheY-mNG* | Pulianmackal et al., 2023 |
| Hn294 | C2 *ΔParC::CheY-mNG* | Pulianmackal et al., 2023 |
| Hn591 | C2 *ParC-mNG* | This study |
| Hn604 | C2 *mTQ-CheW* | This study |
| Hn613 | C2 *ParC-mNG::mTQ-CheW* | This study |
| Hn618 | C2 *MCP1-mTQ* | This study |
| Hn619 | C2 *MCP4-mTQ::ParC-mNG* | This study |
| Hn621 | C2 *MCP3-mTQ* | This study |
| Hn622 | C2 *ParC-mNG::MCP3-mTQ* | This study |
| Hn623 | C2 *ΔParC::MCP1-mTQ* | This study |
| Hn624 | C2 *ΔParP::MCP1-mTQ* | This study |
| Hn627 | C2 *ParP sandwich-mTQ* | This study |
| Hn628 | C2 *ParC-mNG* [$DB^-$] | This study |
| Hn629 | C2 *ΔParC::mTQ-CheW* | This study |
| Hn630 | C2 *ParC-mNG* [$DB^-$]*::mTQ-CheW* | This study |
| Hn634 | C2 *ParC-mNG:: ParP sandwich-mTQ* | This study |
| Hn637 | C2 *ParC-PAmCherry* | This study |
| Hn638 | C2 *ParC* [$DB^-$]*-PAmCherry* | This study |

### MOVIE LEGENDS:

**Movie 1.** Timelapse videos showing chemotaxis array subunits fluorescently labelled in wildtype and Δ*parC* strains. The top row illustrates CheY-mNG, while the bottom row illustrates MCP-mTQ. The left column videos are wildtype and the right columns are Δ*parC*. CheY-mNG timelapse microscopy videos were taken in 5-minute intervals over 6 hours 5 minutes, visualized at 10 fps (3,000x real time). The MCP-mTQ timelapse videos were taken in 2.5-minute intervals over 3 hours and 22 minutes, visualized at 10 fps (1,500x real time). Time annotations reported in hr:min. Scale bar, 2 µm.

**Movie 2.** Timelapse video showing accumulation of a ParC-mNG gradient in a dividing cell. Beginning of the gradient is illustrated with white arrow. Interval between images is 2.5 minutes over 4 hours and 40 minutes, displayed at 10 fps (1,500x real time). Time annotations reported in hr:min. Scale bar, 2 µm.

**Movie 3.** Timelapse microscopy showing the chemotaxis array assembly in a dividing cell. Left panel illustrates mTQ-CheW fluorescence, the middle panel illustrates ParC-mNG fluorescence, and the right panel is a merge of both channels. Timelapse was acquired at 2.5-minute intervals over 5 hours and 37 minutes and displayed at 15 fps (2,250x real time). Time annotations reported in hr:min. Scale bar, 2 µm.

**Movie 4.** Timelapse microscopy videos displaying a comparison between dividing cells with ParC-mNG (left) and ParC [$DB^{-}$]-mNG (right). The ParC-mNG timelapse video was taken in 2.5-minute intervals over 4 hours and 40 minutes displayed at 10 fps (1,500x real time). The ParC [$DB^{-}$]-mNG video was taken in 2.5-minute intervals over 4 hours and 7 minutes, displayed at 10 fps (1,500x real time). Time annotations reported in hr:min. Scale bar, 2 µm.

**Movie 5.** Timelapse microscopy of MCP-mTQ in wildtype (left) and Δ*parP* (right) strains. The wildtype video (excerpt of Movie 1) was taken over 1 hour and 40 minutes in 2.5-minute intervals, displayed at 10 fps (1,500x real time). The Δ*parP* timelapse was taken over 47 minutes in 2.5-minute intervals, displayed at 10 fps (1,500x real time). Time annotations reported in hr:min. Scale bar, 2 µm.

**Movie 6.** Timelapse microscopy showing both ParC-mNG and ParP sandwich-mTQ in a dividing cell. Left panel illustrates ParP sandwich-mTQ fluorescence, the middle panel shows ParC-mNG fluorescence, and the right panel is a merge of both channels. Timelapse was acquired in 2.5-minute intervals over 4 hours and 22 minutes, displayed at 10 fps (1,500x real time). Time annotations reported in hr:min. Scale bar 2 µm.
